# Mechanistic community modeling reconstructs and predicts drug-microbiome-drug interactions in the human gut

**DOI:** 10.64898/2026.12.06.771694

**Authors:** Fabio Cumbo, Bryan Raubenolt, Jayadev Joshi, Natalie Katzenmeyer, Mariam Isayan, Henry Mauricio Chaparro-Solano, Ignacio Fernandez Mata, Jan Claesen, Daniel Blankenberg

**Affiliations:** Computational Life Sciences, Cleveland Clinic Research, Cleveland Clinic, Cleveland, OH 44195, USA; Genomic Sciences & Systems Biology, Cleveland Clinic Research, Cleveland Clinic, Cleveland, OH 44195, USA; Facultad de Ciencias de la Salud, Universidad Autónoma de Bucaramanga, Bucaramanga, 680003, Colombia; Department of Molecular Medicine, Cleveland Clinic Lerner College of Medicine, Case Western Reserve University, Cleveland, OH 44195, USA; Department of Microbial Sciences in Health, Cleveland Clinic Research, Cleveland Clinic, Cleveland, OH 44195, USA

**Author notes:** To whom correspondence should be addressed: Daniel Blankenberg^1,5^, Computational Life Sciences, Cleveland Clinic Research, Cleveland Clinic, 9500 Euclid Avenue, NA2, Cleveland, OH 44195, USA.

**Keywords:** pharmacomicrobiomics, drug-microbiome-drug interactions, dynamic flux balance analysis, Parkinson’s disease, COMT inhibitor, microbiome

## Abstract

The gut microbiome is a hidden pharmacological organ that chemically transforms a vast array of oral medications. Simultaneously, many non-antibiotic drugs exert potent off-target antibacterial effects, fundamentally reshaping the microbial community. The intersection of these two phenomena creates drug-microbiome-drug interactions (DMDIs), wherein one drug alters the microbiome to change the metabolism of a co-prescribed drug. Because these complex interactions evade classical liver-centric drug interaction models, and the combinatorial space of co-prescriptions is prohibitive for purely wet-lab discovery, mechanistic in silico triage is urgently needed.

Here, we present a composable, genome-scale dynamic flux balance analysis framework (μODE) that predicts emergent community drug metabolism from existing genomes, measured enzyme kinetics, and drug susceptibility profiles. By introducing a generalized drug-transformation ecology layer that couples Michaelis-Menten kinetics to enzyme-carrying microbial guilds, our framework translates known single-organism parameters into dynamic community fluxes. Across a public benchmark of 1,480 well-characterized interactions, including digoxin inactivation and irinotecan reactivation, the model accurately recovers the direction of gut drug metabolism (AUROC=0.722). We applied this approach to mechanistically reconstruct a clinically critical DMDI: the interaction between the COMT inhibitor tolcapone and levodopa. Our model quantitatively reproduces how tolcapone’s off-target iron sequestration starves susceptible commensals, driving the competitive release of the iron-independent *Enterococcus faecalis* and subsequently increasing emergent microbial levodopa decarboxylation by 1.38-fold (+38%) *in silico*. Mechanism decomposition confirms that both the iron competition and the shared carrying capacity are necessary to drive this emergent loss. Furthermore, we demonstrate that this framework identifies and quantifies the DMDI-susceptible sub-population directly from pre-treatment gut metagenomes across a 724-subject Parkinson’s disease cohort (490 patients and 234 controls), revealing that a standard static gene-abundance marker mis-stratifies patient liability. Finally, we deploy *in silico* consortium design to nominate an iron-independent commensal keystone capable of suppressing the levodopa-degrading bloom, reducing predicted tolcapone-induced excess drug loss by 45%. By capturing the ecological dynamics of drug-induced competitive release, μODE establishes a predictive triage layer for clinical pharmacomicrobiomics, enabling the rational prioritization of combinatorial interactions and the design of personalized co-prescription strategies. Moving from reconstruction to prospective discovery, we combine experimental *ex vivo* human fecal community measurements (27- to 29-fold *Eggerthella lenta* suppression under high-dose entacapone) with a three-guild iron-competition layer to predict an unreported DMDI in which iron-chelating COMT inhibitors reduce [4Fe-4S]-dependent Cgr2 digoxin inactivation and raise digoxin exposure over an analytic transit timescale on the order of a week.

## MAIN

The human gut microbiome acts as a vast, highly active pharmacological organ, profoundly influencing the efficacy and toxicity of oral medications ^1–4^. On one hand, gut microbial enzymes chemically transform a wide array of drugs, modulating their systemic bioavailability and therapeutic outcomes ^5–8^. Conversely, many orally administered drugs, including targeted therapeutics and non-antibiotics, exert potent off-target antibacterial effects that fundamentally reshape the composition and metabolic capacity of the resident microbial community ^9–12^. Historically, these two phenomena (i.e., microbial drug metabolism and drug-induced microbial remodeling) have been studied in isolation ^13–18^. However, in the densely populated, highly competitive, and resource-limited environment of the gut lumen, they are intrinsically linked ^19,20^.

Clinical pharmacology relies heavily on classical, liver-centric models to predict and prevent drug-drug interactions (DDIs) ^21–23^, focusing primarily on host hepatic enzymes and transporters ^24–27^. Yet, when one drug alters the microbial community to change the metabolism of a co-prescribed drug, it creates a drug-microbiome-drug interaction (DMDI) ^28^ that evades these traditional predictive frameworks.

A clinically critical example of this phenomenon is the interaction between levodopa and catechol-O-methyltransferase (COMT) inhibitors (e.g., tolcapone) ^29,30^, commonly co-prescribed in Parkinson’s disease (PD) therapy ^31–37^. Recent work demonstrated that COMT inhibitors possess an off-target, iron-dependent antibacterial activity ^28,38^ due to their nitro-catechol structure, which chelates luminal iron and starves susceptible gut commensals ^39–43^. This ecological perturbation triggers the competitive release of *Enterococcus faecalis* (a manganese-reliant species with minimal iron dependence; hereafter referred to as functionally iron-independent-harboring tyrosine decarboxylase TyrDC) which subsequently accelerates the pre-systemic conversion of levodopa to dopamine in the gut ^44^. Because the combinatorial space of co-prescriptions, resident microbial strains, and dietary contexts is astronomically large, discovering such DMDIs through purely empirical wet-lab screening represents a severe bottleneck.

Transitioning the clinical pharmacomicrobiome field from empirical discovery to predictive triage requires computational models capable of capturing emergent community dynamics. Existing approaches largely rely on correlative marker-gene abundances or single-organism enzymatic profiling, which fundamentally miss the dynamic, competitive remodeling that occurs when a drug enters a complex ecosystem.

Genome-scale dynamic flux balance analysis (dFBA) offers a mechanistic alternative ^45,46^ by simulating species interactions grounded in metabolic stoichiometry rather than phenomenological fitting ^47,48^. By combining genome-derived metabolic reconstructions ^49–51^ with composable rate-modifier ecology layers that capture specific perturbations, such as nutrient competition and carrying capacity bounds ^52^, we can predict how communities reorganize under pharmacological stress. Crucially, in this context, competitive exclusion (a known characteristic of dFBA) becomes a feature rather than a limitation ^53–55^, allowing the framework to accurately simulate the drug-induced competitive release of resistant, drug-metabolizing taxa.

Here, we introduce a composable, mechanistic framework, μODE ^56^, that integrates dynamic community FBA with a novel generalized drug-transformation ecology layer to predict both gut drug metabolism and three-body DMDIs. By consuming measured inputs (i.e., drug-transformation kinetics from the literature, antibacterial susceptibility mechanisms, genome-scale metabolic models, and pre-treatment metagenome-derived initial abundances) our framework predicts emergent dynamic community remodeling and the resulting microbial transformation flux.

We first demonstrate that this model correctly predicts the direction of gut drug metabolism across a 1,480-pair public benchmark of well-characterized drug-microbe pairs. We then deploy the framework to mechanistically reconstruct the tolcapone-levodopa DMDI in silico, anchored by molecular-scale classical dynamics parameters. Furthermore, we show that this mechanistic approach can identify and quantify patient vulnerability directly from baseline metagenomes, providing actionable stratifications that raw static marker-genes inherently miss. Finally, we use in silico consortium design to nominate mitigating iron-independent commensal keystones capable of suppressing the levodopa-degrading bloom. Moving from retrospective reconstruction to prospective prediction, we further integrate re-analyzed human fecal community data with a three-guild iron layer to predict an unreported interaction between entacapone and digoxin, anchored by measured *Eggerthella lenta* iron starvation, double iron-gating Cgr2, and a week-scale intestinal washout onset. While predicting absolute host pharmacokinetic magnitudes and serum drug levels remains outside the scope of this well-mixed formulation, μODE reliably predicts the direction, mechanism, threshold-crossing, and relative rankings of microbial drug metabolism, shrinking the wet-lab search space.

## RESULTS

To model both the ecological remodeling induced by drugs and the microbial metabolism of those drugs within a single unified framework, we extended a dFBA architecture ^57,58^. In this environment, genome-scale metabolic models (GEMs) of individual bacterial strains share a common extracellular metabolite pool and compete for nutrients based strictly on genome-derived stoichiometry. However, microbial drug metabolism often depends on highly specialized, horizontally acquired enzymes that are not reliably captured by standard metabolic network reconstructions. To bridge this gap, we introduced composable ecology layers, i.e., modular, stackable components that modify per-cell rates at each integration step without altering the underlying genome-scale models. Each layer implements one or more well-defined hooks: a growth-rate modifier, an exchange/metabolite-rate modifier, an extra death term, additional (non-GEM) metabolite pools, and observables. Because layers are independent and composable, a complex drug-microbiome interaction is assembled from separately founded mechanisms rather than hard-coded: the three-body tolcapone-levodopa interaction, for instance, emerges from stacking three layers, a drug-transformation layer, an iron-competition layer, and a shared-carrying-capacity layer, each parameterized from measured biology (Figures 1B and 1C).

**Figure 1:**
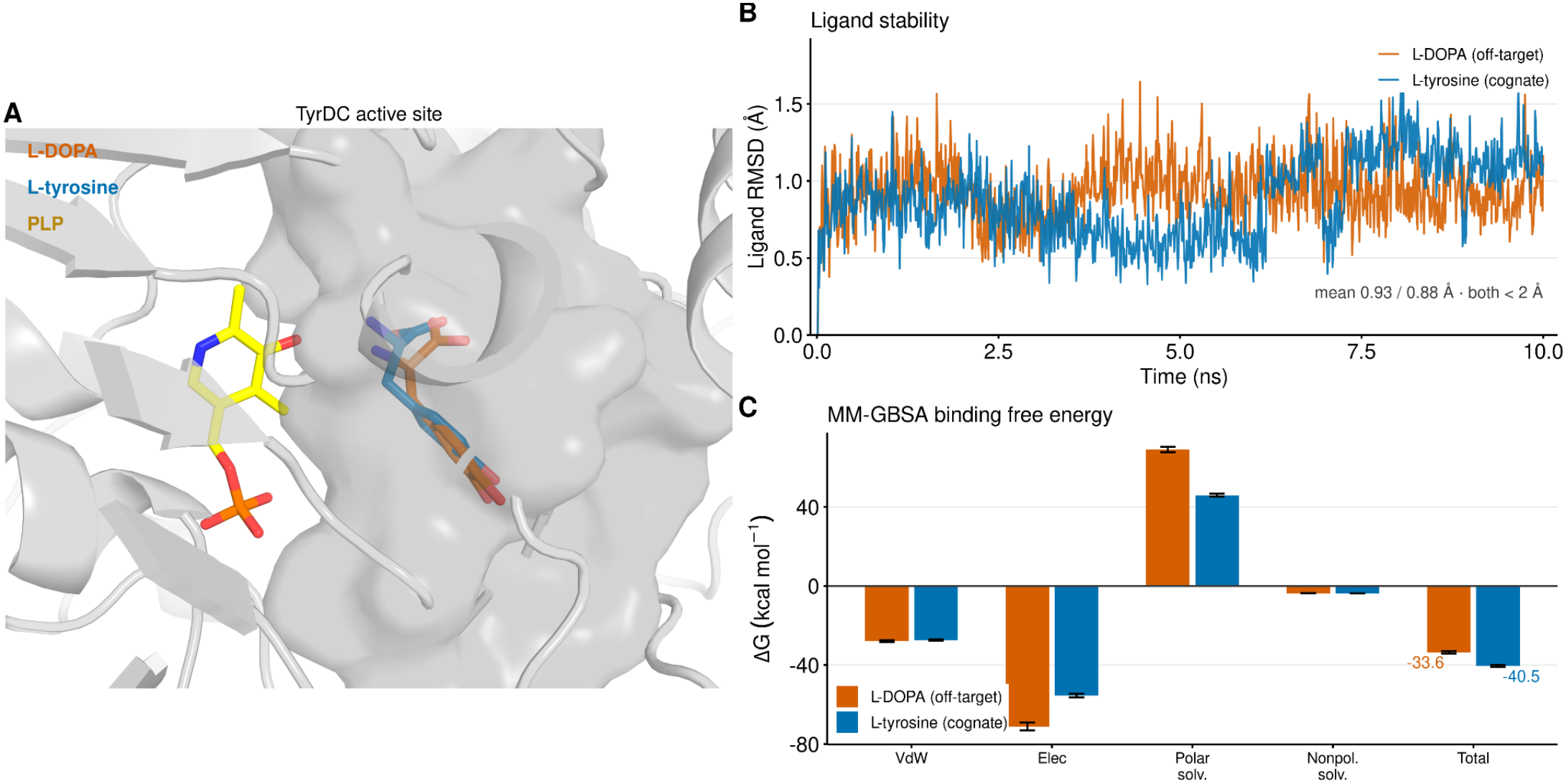
All-atom classical molecular dynamics (10 ns) of Enterococcus faecalis tyrosine decarboxylase (TyrDC; PDB 5HSJ) with the pyridoxal-5′-phosphate (PLP) cofactor bound. Panel A – The TyrDC active site: the cognate substrate L-tyrosine (blue) and the off-target substrate L-DOPA (orange) occupy the same pocket adjacent to the PLP cofactor (yellow) with near-identical binding geometry, the structural basis for the substrate-promiscuous decarboxylation of levodopa. Panel B – Ligand root-mean-square deviation over the trajectory; both substrates remain stably bound (mean 0.93 and 0.88 Å; both < 2 Å throughout). Panel C – Single-trajectory MM-GBSA binding free energy and its energy-component decomposition (van der Waals, electrostatic, polar [generalized-Born] and nonpolar solvation, and total; error bars, s.e.m. over 50 frames): the cognate L-tyrosine is the more favourable binder (ΔG_bind = −40.5 kcal mol⁻¹) than L-DOPA (−33.6 kcal mol⁻¹), consistent in direction with the enzyme’s ∼5-fold substrate preference. The large, opposing electrostatic and polar-solvation terms nearly cancel, inflating the apparent magnitude, so the experimental K_m_ (1.5 mM) and ∼5-fold preference remain the quantitative anchors.

Rather than modifying the underlying GEMs, this approach functionally separates specialized enzymatic drug conversion from core primary metabolism. It applies a continuous, deterministic, per-cell transformation rate to any organism assigned to a specific enzyme guild (e.g., taxa harboring tyrosine decarboxylase, tyrDC). At each integration step, the model draws from a parent drug pool and deposits into a product pool utilizing Michaelis-Menten kinetics. Crucially, this architecture relies strictly on measured biological inputs rather than phenomenological fitting: we assign enzyme guilds based on proteomic or genetic annotations, and we parameterize the Michaelis constant (*K_m_*) and maximum enzymatic rate (*v_max_*) directly from published in vitro enzymatic assays (Table 1; mathematical derivation detailed in Methods).

**Table 1:** Ecology-layer parameterization for each modelled drug interaction. Every value is a measured or literature-derived input (or flagged representative), not a μODE output. For each drug: interaction type; transforming enzyme (EC) and guild taxa; drug-transform *K_m_* and *v*_*max*_ with source; and, for the tolcapone DMDI, the iron-competition + shared-carrying-capacity parameters. For entacapone, chelation potency is set equal to tolcapone (1.0/μM) from experimental Fe(III) stability data (pFe 19.3), not from simulation).

| **Drug** | **Type** | **Enzyme (EC)** | **Guild taxa** | **Km** | **vmax / mechanism params** | **Source** | **Iron-competition & carrying-capacity (DMDI, shared)** |
|---|---|---|---|---|---|---|---|
| Levodopa | III (DMDI transform arm) | TyrDC (EC 4.1.1.25) | *E. faecalis* V583 | 1.5 mM | 3.0 (repr.) | Maini Rekdal 2019 (Km); Verdegaal 2026 | Fe_total 20 uM; Monod Ks 1 uM; K 0.3 gDW/L; iron-dependent guild = 5 commensals; *E. faecalis* Mn-reliant (exempt) |
| Tolcapone (co-drug) | III (DMDI trigger) | N/A (iron chelation) | N/A | N/A | chelation 1.0/uM; 60 uM q12h; t1/2 6h | Verdegaal 2026 (iron sequestration) | – |
| Entacapone (co-drug) | III (DMDI trigger, same class) | N/A (iron chelation) | N/A | N/A | chelation 1.0/µM (=tolcapone); est. colonic ~1,965 µM | Fe(III) pFe 19.3 (J Pharm Sci 1997, PMID 9232524); entacapone gut iron sequestration (Nat Microbiol 2024, s41564-024-01853-0) | – |
| Digoxin | I (inactivation) | Cgr2 (cardiac glycoside reductase) | *Eggerthella lenta* | repr. | 3.0 (repr.); ~0 under +arginine | Haiser 2013 (cgr; arginine repression) | – |
| Irinotecan (SN-38G) | II (reactivation/toxification) | beta-glucuronidase (EC 3.2.1.31) | GUS+ (*E. coli* K-12) | repr. | 3.0 (repr.) | Wallace 2010 | – |

As a foundational validation, we simulated single-organism continuous culture. The dynamic model correctly coupled emergent transformation flux to both guild biomass expansion and local substrate availability. It accurately reproduced the theoretical direction, kinetic saturation limits, and temporal dynamics of single-strain drug depletion, providing a fully mechanistic baseline without requiring de novo parameter tuning.

### Molecular-scale grounding of the DMDI

To establish the molecular basis of the levodopa-TyrDC interaction, we performed all-atom classical molecular dynamics of *Enterococcus faecalis* tyrosine decarboxylase (TyrDC; PDB 5HSJ) in complex with its cognate substrate L-tyrosine and with the off-target substrate L-DOPA, each with the pyridoxal-5’-phosphate (PLP) cofactor bound. Docking placed both substrates in the same active-site pocket adjacent to the PLP cofactor, with comparable affinity (L-DOPA −6.0, L-tyrosine −5.8 kcal mol⁻¹) and near-identical binding geometry (Figure 1A). Over 10 ns of production molecular dynamics per complex (following energy minimization and 300 ps of NVT/NPT equilibration, 2 fs time step), both substrates remained stably bound, with ligand root-mean-square deviations below 2 Å throughout (mean 0.93 Å for L-DOPA and 0.88 Å for L-tyrosine; Figure 1B), confirming that the TyrDC active site accommodates L-DOPA and providing the structural basis for the substrate-promiscuous decarboxylation that drives pre-systemic levodopa loss. Single-trajectory MM-GBSA ranked the cognate substrate L-tyrosine as the more favorable binder (ΔG_bind = −40.5 ± 0.5 kcal mol⁻¹) relative to L-DOPA (−33.6 ± 0.6 kcal mol⁻¹), in the direction expected from the enzyme’s ∼5-fold preference for its native substrate (Figure 1C). As is well documented for single-trajectory MM-GBSA of zwitterionic ligands, the absolute magnitude of this preference is overestimated. The large electrostatic and polar-solvation terms nearly cancel (Figure 1C), and a 5-fold difference in K_m_ corresponds to only ≈0.9 kcal mol⁻¹; the simulations therefore corroborate the direction and structural rationale of the preference, while the experimental K_m_ (∼1.5 mM) and ∼5-fold selectivity remain the parameters constraining the tyrDC decarboxylation flux in the drug-transform layer.

We next considered the two nitrocatechol COMT inhibitors co-prescribed with levodopa in clinical practice, tolcapone and entacapone. Both share the catechol iron-coordinating pharmacophore and comparable acidity, and entacapone forms a high-affinity ferric complex (Fe(III) pFe = 19.3) ^59^; entacapone was recently shown, independently, to disrupt the gut microbiome by sequestrating iron ^60^. We therefore assigned tolcapone and entacapone equal iron-sequestration potency in the iron-competition layer. While the two drugs are not clinically interchangeable (tolcapone carries hepatotoxicity risks that restrict its use compared to entacapone), they share the same nitrocatechol iron-binding chemistry. Moreover, both achieve substantial luminal exposure: tolcapone is absorbed in the upper gastrointestinal tract (∼65% bioavailability, with ∼60 μM luminal exposure modeled here), whereas entacapone’s lower oral bioavailability (∼35%) leaves an even larger unabsorbed fraction reaching the distal gut (estimated colonic concentration ∼1,965 μM). Under this grounding, μODE predicts that entacapone drives the same tyrDC-mediated levodopa loss as tolcapone: in the forward liability map (Figure 6C), entacapone produces liability identical to tolcapone across all carrier contexts (up to 3.89 mM extra pre-systemic dopamine at low carrier), and the liability is relieved not by substituting one COMT inhibitor for another but by restoring luminal iron or introducing an iron-independent keystone. Entacapone should therefore raise pre-systemic levodopa decarboxylation in tyrDC carriers, testable in E. faecalis culture or ex vivo fecal communities dosed with levodopa ± entacapone ± iron.

### μODE recovers the direction of gut drug metabolism across a wet-lab benchmark

Before applying our model to complex multi-drug community interactions, we benchmarked its ability to predict the baseline direction of single-drug microbial metabolism. We compiled a comprehensive public dataset of 1,480 drug-microbe pairs (comprising 20 characterized drugs and 29 transforming enzymes), leveraging large-scale in vitro depletion matrices. We parameterized the drug-transformation layer for each characterized pair (Table 1) and simulated the interaction in single-species in silico cultures.

This drug ✕ taxon space is vast and unevenly occupied (Figure 2). Across the screen of Zimmermann et al. 2019, 158 drugs are depleted by more than 30% by at least two of 76 gut bacterial strains, and metabolic capacity is strongly concentrated: the *Bacteroidetes* are 38% of strains but account for 59% of all high-depletion events, with cardiovascular drugs depleted almost exclusively by that clade (34% of pairs versus 4-10% for other phyla) while gastrointestinal drugs are depleted broadly (25-53%; Figure 2A). Universality is nevertheless the exception; the median drug is depleted by only 12 of 80 strains (Figure 2B). Against this background the three substrates we model behave very differently: entacapone and sulfasalazine are depleted by 70 and 67 strains, whereas digoxin ranks 100th of 158 and is depleted by only 9, none of them *Eggerthella lenta* (Figure 2C-D), a discrepancy we return below.

**Figure 2:**
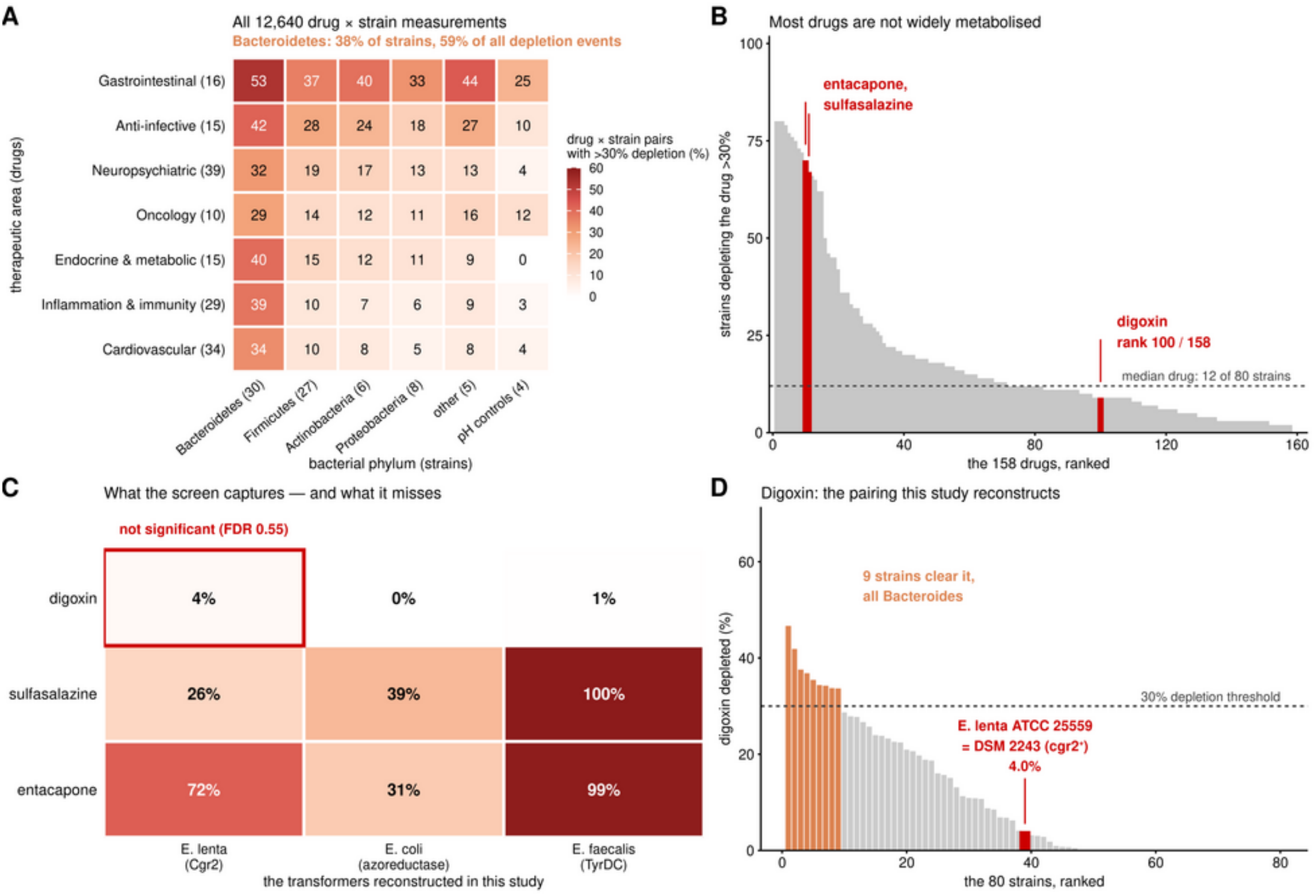
The combinatorial gut pharmacomicrobiome that μODE triages. All panels derive from the same 12,640 measurements of the anaerobic drug-strain screen of Zimmermann et al. 2019: 158 orally administered drugs against 80 columns comprising 76 human gut bacterial strains and 4 abiotic pH controls, the latter retained throughout as an internal negative control. Drugs depleted by more than 30% by at least two columns are shown. <u>Panel A</u> – All measurements, aggregated to therapeutic area ✕ bacterial phylum; each cell is the percentage of drug ✕ strain pairs in that block showing more than 30% depletion. Exposure is uneven along both axes: the *Bacteroidetes* clade is 38% of the columns but accounts for 59% of all high-depletion events, and cardiovascular drugs are depleted almost exclusively by *Bacteroidetes* (34% of pairs versus 4-10% for every other phylum) whereas gastrointestinal drugs are depleted broadly by all of them (25-53%). The pH-control column is the internal check on that last observation: near-zero for most areas but 25% for gastrointestinal drugs, because that group contains the acid-labile proton-pump inhibitors, so part of their apparent universality is chemical degradation rather than microbial metabolism. <u>Panel B</u> – Every drug ranked by the number of columns that deplete it. Three drugs (melphalan, omeprazole, tenatoprazole) are depleted by all 80, and entacapone and sulfasalazine by 70 and 67 respectively, but the median drug is depleted by only 12 of 80. Metabolic liability is therefore a property of specific drug-taxon pairs rather than a general property of the gut community, which is what makes it predictable in principle. <u>Panel C</u> – The three substrates of the drug-microbiome-drug interactions reconstructed in this study against the three transforming organisms, as measured in the same screen. Sulfasalazine and entacapone are depleted strongly and reproducibly, including by the organisms whose enzymes are responsible. Digoxin is not: no transformer depletes it, and the *E. lenta* value is not significant (4%, FDR 0.55; outlined). <u>Panel D</u> – Depletion of digoxin by each of the 80 columns, ranked. Only 9 exceed the 30% threshold and all nine are *Bacteroides*; digoxin ranks 100th of the 158 drugs (median depletion 3.1%). The single *E. lenta* isolate in the screen depletes digoxin by 4.0%, even though that isolate, ATCC 25559, is the type strain DSM 2243, the cgr-positive organism whose Cgr2 reductase inactivates digoxin *in vivo*; cgr expression is repressed by arginine and the screen is run in rich medium. A drug ✕ taxon depletion screen therefore reports which transformations are expressed under one set of conditions, not which are encoded and inducible. That gap (large-scale, wet-lab-bound and blind to regulated activity) is what μODE triages *in silico* by predicting the direction of metabolism from enzyme-guild carriage together with the conditions that gate it.

The framework successfully recovered the fundamental direction of gut drug metabolism (909 metabolized pairs), correctly classifying a drug as metabolized or not metabolized by a given strain with a classification area under the receiver operating characteristic curve (AUROC) of 0.722, compared to a guild-shaffle permutation null of 0.555 (95% CI 0.505-0.605), achieving a sensitivity of 0.584 and specificity of 0.820 (Figure 3A).

**Figure 3:**
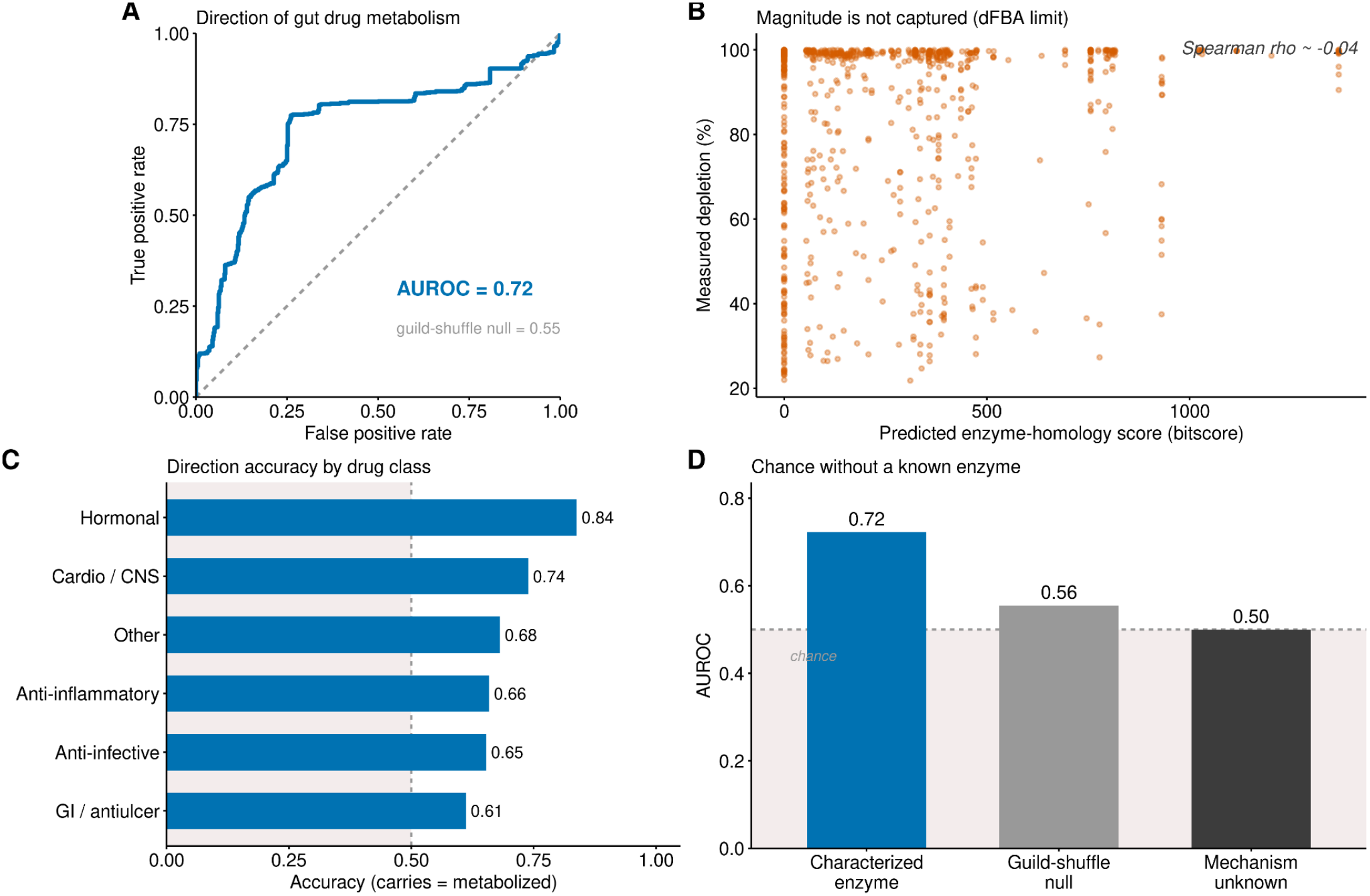
μODE recovers the direction of gut drug metabolism across a wet-lab benchmark. Direction benchmark across N=1,480 drug-microbe pairs (20 characterized drugs ✕ 29 transforming enzymes; 909 metabolized), guild assignment by enzyme homology (e-value<1e-10, pident≥30%), data from Zimmermann et al. 2019. Panel A – ROC/confusion of predicted metabolized-vs-not against measured: direction AUROC=0.722 vs a permutation null of 0.555 (95% CI 0.505-0.605); sensitivity 0.584, specificity 0.820. Panel B – Predicted score vs measured relative depletion on metabolized pairs. The magnitude of depletion is not predicted: predicted score and measured depletion are uncorrelated (Spearman ρ = −0.043, n=909). The benchmark therefore supports the direction of metabolism and not its extent, and this panel is included as an explicit limit of the framework. Panel C – Per-drug-class direction accuracy. Panel D – Direction AUROC for the 1,480 pairs with a characterized transforming enzyme (0.722), for the same pairs under the guild-shuffle null also reported in Panel A (0.555), and for the 18,574 pairs whose transformation mechanism is uncharacterized (0.500). The dashed line marks chance. Predictive accuracy falls to chance when no transforming enzyme has been characterized.

However, in line with the known limitations of dFBA yield-quality and flux-routing degeneracy, the absolute quantitative magnitude of simulated drug depletion was essentially uncorrelated with measured in vitro magnitudes (Spearman ρ = −0.043). We explicitly present this metric as a limit of dFBA frameworks (Figure 3B, x-axis). Furthermore, a detailed failure taxonomy (Figure 3D) revealed that predictive accuracy collapsed to near random chance for pairs where the microbial transformation mechanism remains uncharacterized. Thus, our approach effectively serves as a mechanistic triage tool that reliably predicts the direction of drug metabolism, provided the specific enzyme is characterized (Table 2).

**Table 2:** Benchmark of predicted vs measured drug-metabolism direction. Summary: 1,480 pairs, 20 drugs x 74 strains; direction AUROC 0.722 (null 0.555); sensitivity 0.584, specificity 0.82; magnitude Spearman ρ=-0.043 (weak). Guild assignment is by homology to characterized transforming enzymes (Zimmermann 2019, e-value<1e-10, pident>=30%). Per-drug “direction accuracy” is a thresholded agreement and varies around the 0.72 aggregate AUROC (the ROC uses the continuous score).

| **Drug** | **Strain tested** | **Metabolized (measured)** | **Predicted carries (guild homology)** | **Direction accuracy** |
|---|---|---|---|---|
| Famciclovir | 74 | 30 | 31 | 0.91 |
| Diltiazem | 74 | 13 | 6 | 0.91 |
| Norethindrone acetate | 74 | 34 | 25 | 0.88 |
| Levonorgestrel | 74 | 21 | 25 | 0.84 |
| Diflorasone Diacetate | 74 | 23 | 21 | 0.78 |
| Deflazacort | 74 | 29 | 19 | 0.78 |
| Roxatidine acetate | 74 | 35 | 40 | 0.77 |
| Nitrendipine | 74 | 59 | 52 | 0.74 |
| Pericyazine | 74 | 8 | 27 | 0.74 |
| Drospirenone | 74 | 10 | 25 | 0.74 |
| Entacapone | 74 | 67 | 49 | 0.73 |
| Tinidazole | 74 | 64 | 59 | 0.72 |
| Racecadotril | 74 | 38 | 41 | 0.72 |
| Diacetamate | 74 | 70 | 44 | 0.62 |
| Bisacodyl | 74 | 74 | 44 | 0.59 |
| Phenazopyridine | 74 | 58 | 30 | 0.57 |
| Sulfasalazine | 74 | 61 | 26 | 0.45 |
| Pantoprazole | 74 | 74 | 27 | 0.36 |
| Artemisinin | 74 | 73 | 24 | 0.34 |
| Danazol | 74 | 68 | 19 | 0.31 |

### A COMT inhibitor’s off-target iron sequestration releases a levodopa-degrading *Enterococcus in silico*

Having established the framework’s baseline accuracy, we deployed it to mechanistically reconstruct a critical DMDI: the interference of COMT inhibitors with levodopa. We constructed an in silico defined consortium mirroring the ex vivo human fecal communities detailed in recent literature. This community consisted of *Enterococcus faecalis* (an iron-independent, tyrDC+ levodopa-degrading guild member) and five representative iron-dependent commensals known to be highly susceptible to the off-target iron sequestration of the COMT inhibitor tolcapone.

We subjected this defined community to two simulated treatment arms: levodopa alone (-COMT-I) and levodopa co-prescribed with tolcapone (+COMT-I). To represent tolcapone’s specific pharmacodynamics, we implemented an iron-competition layer coupled with a shared-carrying-capacity layer. In the +COMT-I arm, tolcapone’s nitro-catechol structure chelated luminal iron, starving the iron-dependent commensal populations. Grounded in the genome-derived metabolic stoichiometry of the dFBA core, this suppression freed previously contested spatial and nutrient niches. Consequently, the manganese-reliant, iron-independent E. faecalis underwent profound competitive release, expanding its biomass by 2.9-fold relative to the -COMT-I baseline (Figure 4A).

**Figure 4:**
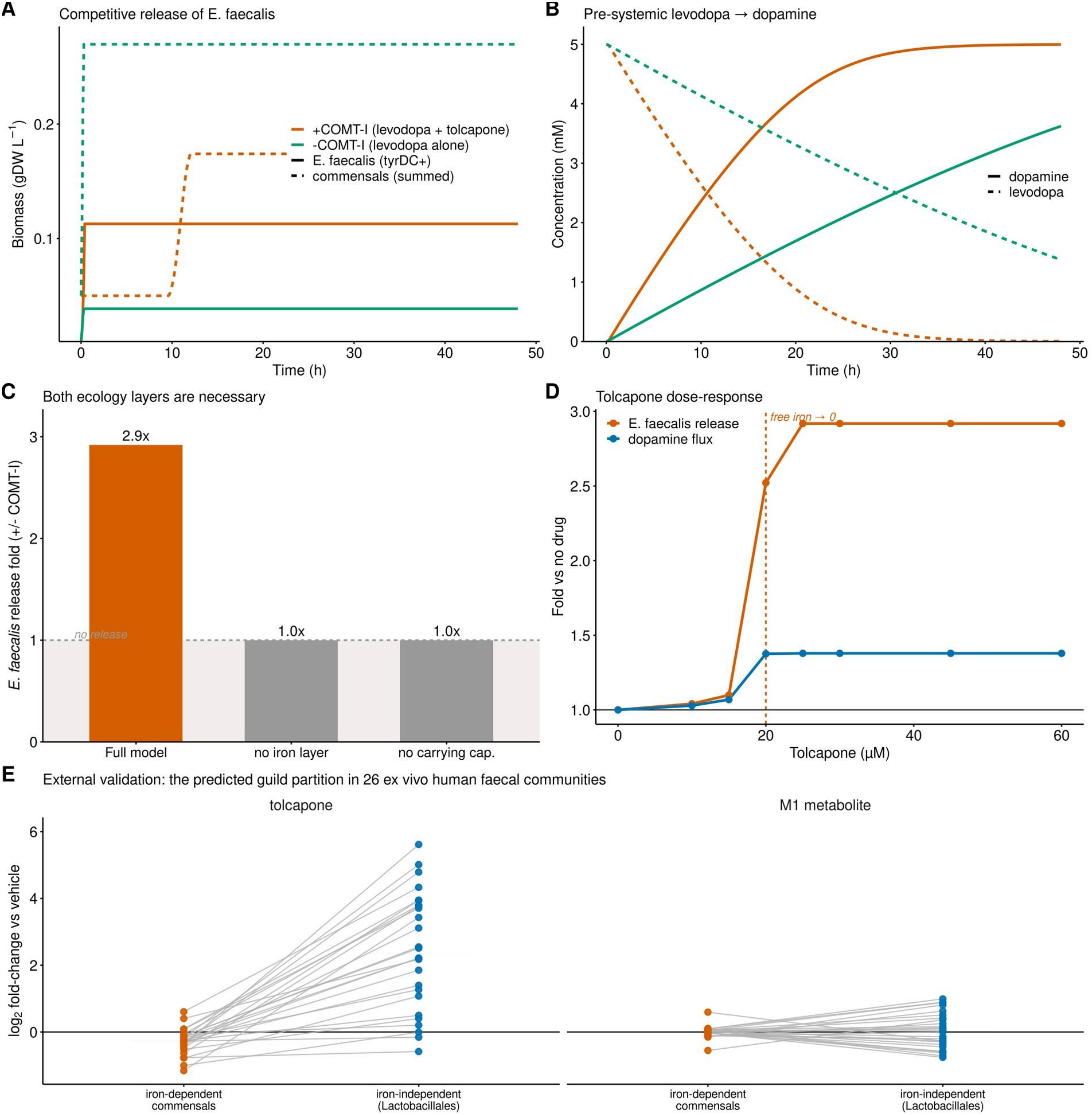
Reconstruction of the tolcapone-Enterococcus-levodopa DMDI and external validation of its guild structure. The centerpiece DMDI on a defined consortium (E. faecalis V583 tyrDC+ plus five iron-dependent commensals). Panel A – Biomass trajectories, -COMT-I (levodopa alone) vs +COMT-I (+tolcapone): E. faecalis is released 2.9-fold under +COMT-I as tolcapone chelates iron and starves the commensals. Panel B – Emergent pre-systemic levodopa → dopamine: cumulative luminal dopamine (in the closed, non absorbing compartment) rises 1.38-fold (+38%; 3.62 → 5.00 mM) under +COMT-I. Panel C – Layer ablation: removing iron-competition abolishes the release (dopamine 3.39, comparable to the 3.62 mM -COMT-I baseline); removing shared-carrying-capacity lets the community explode to 8.76 gDW/L (unphysical). Both the iron-competition and the shared-carrying-capacity layer are therefore individually necessary for the interaction. Panel D – Tolcapone dose-response: sigmoidal switch that turns on ∼20 μM (where chelation drives free iron below the commensals’ requirement; free iron → 0 at 60 μM). Panel E – External validation of the guild partition. Per-community log2 fold-change in the iron-dependent commensal class and the iron-independent Lactobacillales under 50 μM tolcapone or its M1 metabolite, relative to vehicle, across the 26 ex vivo human faecal communities of Verdegaal et al. (their Supplementary Table 16). Grey lines join the two guilds within a community; crossbars mark medians. Tolcapone separates the guilds in the predicted directions in 26/26 communities (p < 10^-4^); the M1 metabolite moves neither class, confirming the restructuring is drug-specific.

Because the drug-transformation layer dynamically couples levodopa decarboxylation to tyrDC guild biomass, the ecological expansion of E. faecalis drove a compounding increase in the emergent community-level metabolic flux. The pre-systemic conversion of levodopa to dopamine increased 1.38-fold (+38%, jumping from 3.62 mM to 5.00 mM cumulative luminal product in the closed, non-absorbing simulation; Figure 4B). By consuming only published genomes, iron-biology principles, and known enzyme kinetics, the model successfully reconstructed the exact direction and ecological mechanism of the tolcapone-levodopa DMDI in silico.

### The predicted guild partition is confirmed in *ex vivo* human communities

The ecological partition that drives this reconstruction (iron-dependent commensals starved, iron-independent *Lactobacillales* released) is an assumption of the model rather than an output of it. We therefore tested it directly against the 26 *ex vivo* human faecal communities of Verdegaal et al., each dosed with 50 µM tolcapone, its metabolite M1, or vehicle (their Supplementary Table 16).

Tolcapone separated the two predicted guilds in opposite directions. The iron-dependent class fell in 22 of 26 communities (median log, fold-change −0.264, Wilcoxon p = 5 ✕ 10^-4^), while the iron-independent *Lactobacillales* rose in 23 of 26 (median +2.362, p < 10^-5^). In a paired comparison, the iron-dependent class fell further than the iron-independent class in 26 of 26 communities (median difference −2.545 log2, p < 10^-4^; Figure 4E), so the effect is a restructuring of the community along the predicted axis rather than broad suppression.

Three controls support this. First, the restructuring is drug-specific: the metabolite M1 moved neither class (iron-dependent +0.004, *Lactobacillales* +0.025; paired against tolcapone p = 4 ✕ 10^-4^ and p < 10^-4^ respectively). Second, the release is not confined to the taxon already reported: excluding *Enterococcus*, the remaining eleven *Lactobacillales* genera rose in 21 of 26 communities (median +2.114, p = 4 ✕ 10^-5^). Third, the separation is not an artefact of compositional closure, persisting under a centered log-ration transform (26 of 26, p < 10^-5^).

### Both iron competition and carrying capacity are individually necessary for the interaction

To definitively confirm that the simulated DMDI is an emergent property of the three-body system and not an artifact of an isolated parameter, we conducted an in silico mechanism decomposition via systematic layer ablation.

When we ablated the iron-competition layer (simulating tolcapone administration without its off-target iron chelation), the susceptible commensals maintained robust colonization and suppressed the *E. faecalis* bloom. Consequently, the resulting extracellular dopamine remained at 3.39 mM, in the general range of the -COMT-I baseline (3.62 mM). Conversely, when we ablated the shared-carrying-capacity layer, the community unphysically exploded to 8.76 gDW/L, decoupling the species from the zero-sum competitive dynamics required for the interaction (Figure 4C). This ablation confirms that both the iron starvation and the shared ecological carrying capacity are individually necessary and jointly sufficient to drive the emergent drug loss, perfectly mirroring the in vivo biological mechanism. Furthermore, a leave-one-member-out analysis confirmed that this competitive release is ecologically specific and strictly requires the presence of the iron-dependent commensal niche (Supplementary Figure S1).

### The interaction strengthens with COMT-inhibitor exposure via a distinct concentration threshold

Because our framework natively simulates temporal dynamics, we next evaluated how clinical dosing schedules impact the strength of the interaction. By sweeping across a parameter grid of COMT-I dose concentrations, we observed that the competitive release of *E. faecalis* and the resulting levodopa depletion exhibit distinct, non-linear threshold behavior (Figure 4D).

Under sub-inhibitory tolcapone concentrations, iron sequestration was insufficient to trigger a durable *E. faecalis* expansion. However, at exposures near 20 µM, the simulation crossed a tipping point where chelation drove free iron below the commensals’ required threshold, triggering the DMDI. Extracellular free iron was driven completely to 0 at 60 µM tolcapone. Extensive sensitivity analyses confirmed that while absolute flux magnitudes varied, the direction of the DMDI (increased levodopa loss upon tolcapone addition) remained highly robust across biologically plausible parameter regimes (Supplementary Figure S2).

### Pre-treatment metagenomes identify the DMDI-susceptible sub-population that a gene marker mis-stratifies

Transitioning from mechanistic reconstruction to clinical translation, we investigated whether the dynamic model could identify and quantify patient vulnerability directly from pre-treatment microbiomes. We seeded the framework with initial species relative abundances derived from a real gut metagenome cohort of n=724 subjects (490 Parkinson’s disease PD patients and 234 healthy controls). We simulated the +COMT-I regimen for each patient-specific community to calculate a mechanistic “liability score”: the integrated levodopa-to-dopamine transformation capacity over the clinical dosing window.

Across the cohort, 187 patients carried the static K18933 gene-family marker (KEGG K18933), while 115 carried the specific iron-independent *Enterococcus* needed to power the DMDI cascade. Crucially, the standard static gene marker fundamentally mis-stratified the dynamically vulnerable population: only 35 patients occupied the overlap (Spearman ρ = −0.50, p = 2.85 ✕ 10^-18^; Figure 5A). These guilds are phylogenetically coherent across the cohort (Supplementary Figure S3).

**Figure 5:**
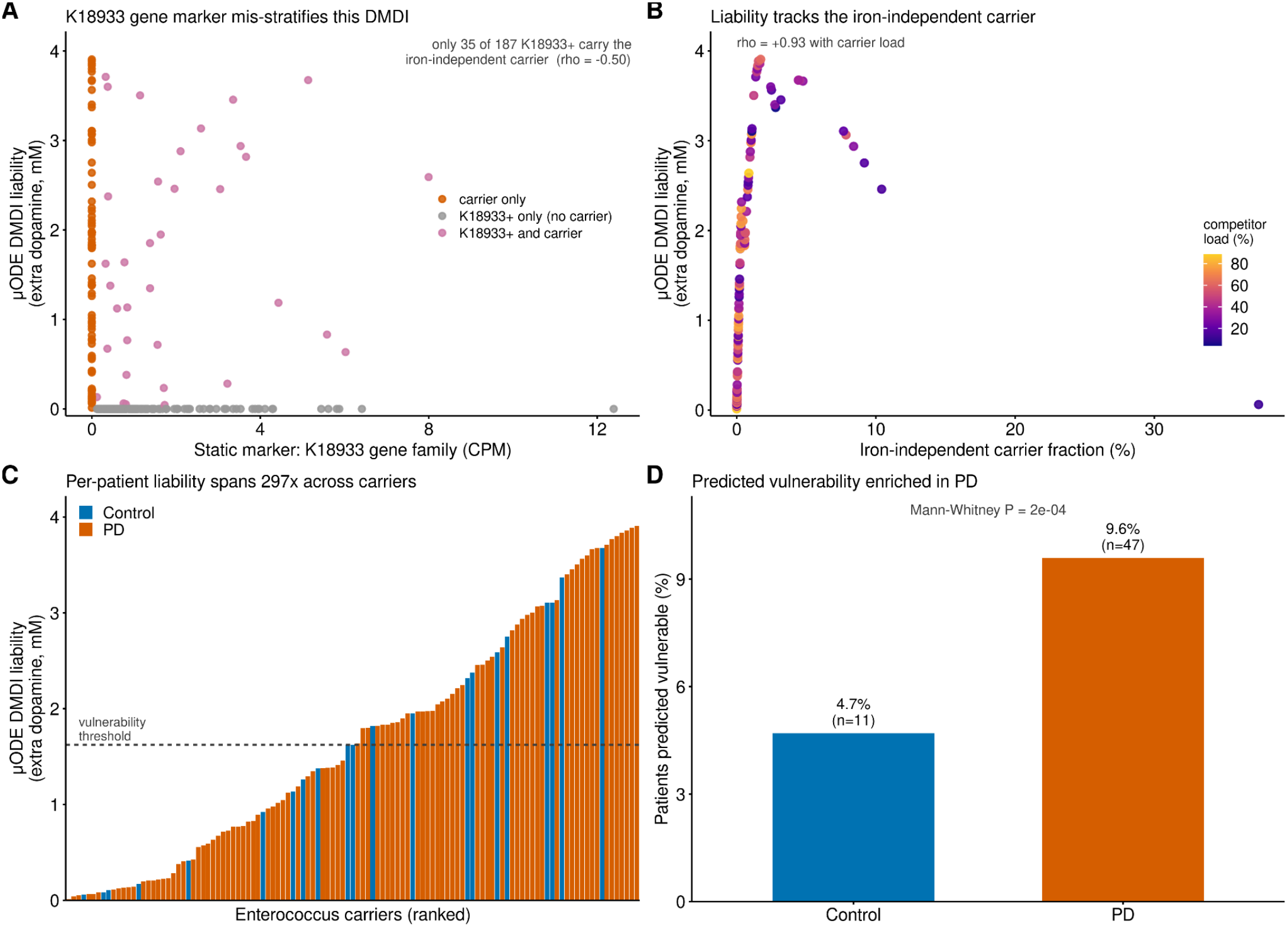
µODE identifies and quantifies the DMDI-susceptible sub-population that a static gene-family marker mis-stratifies. Patient analysis across a real PD gut-metagenome cohort (Wallen et al. 2022; n=724 = 490 PD + 234 controls, shotgun). Per patient we compute µODE’s dynamic DMDI liability (extra pre-systemic dopamine under +tolcapone) with the validated Figure 4 mechanism seeded at the patient’s own carrier:competitor composition. <u>Panel A</u> – Static K18933 gene family vs µODE liability: the gene marker and the iron-independent *Enterococcus* carrier the DMDI requires flag largely different patients — only 35 of 187 K18933+ subjects carry the carrier (Spearman ρ=-0.50, p=2.85 ✕ 10^-18^). <u>Panel B</u> – Within the 115 carriers, liability tracks the iron-independent carrier load (ρ = 0.93) and competitor niche, but not the K18933 gene family (ρ = 0.04). <u>Panel C</u> – Per-patient liability spans 297-fold (0.013-3.9 mM) across carriers; PD dominates the high-liability tail. <u>Panel D</u> – Predicted DMDI vulnerability is enriched in PD vs controls (9.6% vs 4.7%, Mann-Whitney p=2 ✕ 10^-4^). van Kessel 2019 reported a correlation between tyrDC gene abundance measured by targeted qPCR and daily levodopa dose (r=0.66); K18933 is a metagenomic gene-family marker, not that assay (see Methods).

Within the 115 mechanistic carriers, the simulated liability score varied massively (ranging from 0.013 mM to 3.9 mM, a 297-fold span; Figure 5C). This dynamic liability strongly tracked the iron-independent carrier fraction (ρ = 0.93) and competitor niche space, but was uncorrelated with raw K18933 gene-family abundance (ρ = 0.04; Figure 5B). The dynamic analysis revealed that predicted DMDI vulnerability was significantly enriched in the PD population compared to healthy controls (9.6% vs 4.7% highly vulnerable, Mann-Whitney U p = 2 ✕ 10^-4^; Figure 5D; Table 3). This demonstrates that while static gene-abundance markers miss dynamic ecological potential, mechanistic models can accurately identify the sub-population clinically at risk.

**Table 3:** Cohort and predicted DMDI-liability stratification. Wallen et al. 2022 PD gut-metagenome cohort (n=724 = 490 PD + 234 controls). Per stratum: K18933 gene-family abundance, iron-independent Enterococcus carrier prevalence, μODE liability, predicted-vulnerable fraction. Headline: K18933+ 187, carrier+ 115, overlap 35; liability 0.013-3.9 mM (297x); PD 9.6% vs control 4.7% vulnerable (MWU p=2 ✕ 10^-4^). van Kessel 2019 (r=0.66, tyrDC qPCR vs levodopa dose) as external clinical anchor.

| **Stratum** | **n** | **K18933+** | **Enterococcus carrier+** | **Liability medium (mM)** | **Liability max (mM)** | **Predicted vulnerable (%)** |
|---|---|---|---|---|---|---|
| All (Wallen 2022) | 724 | 187 | 115 | 1.623 | 3.906 | 8.0 |
| Parkinson’s disease | 490 | 149 | 94 | 1.548 | 3.906 | 9.6 |
| Control | 234 | 38 | 21 | 1.623 | 3.675 | 4.7 |

### *In silico* consortium design nominates an iron-independent keystone that suppresses the levodopa-degrading bloom

Because this computational approach allows for rapid iteration over the vast combinatorial space of microbial interactions, it offers a rational platform for designing targeted interventions. We utilized the framework to screen an in silico library of 16 common gut commensals, seeking to identify keystone taxa capable of therapeutically mitigating the DMDI.

When screening candidate commensals added to the DMDI community under the +tolcapone condition, the model revealed that rescue strictly requires iron-independence. Naïve, iron-dependent probiotics failed universally: while they provided a minor 7-12% bloom suppression, they achieved only a ∼0.1% dopamine reduction because tolcapone starved them just as effectively as the native commensals.

Conversely, the top candidate keystone, *Streptococcus salivarius* (a manganese-reliant, tyrDC-negative lactic acid bacterium), efficiently occupied the precise ecological niche vacated by the starved commensals. By consuming the newly available resources despite the iron depletion, *S. salivarius* is predicted to outcompete *E. faecalis*, suppressing its competitive release by 54% (Figure 6A). Co-administration of this in silico keystone removed 45% of the tolcapone-induced excess dopamine (representing a 12% absolute reduction in total drug loss; Figure 6B). Expanding this approach, we generated a forward-prediction heatmap of DMDI liabilities across varying COMT-inhibitors and co-prescribed pairs (Figure 6C) to prioritize future clinical testing. Strikingly, entacapone (a second nitrocatechol COMT inhibitor often considered gentler) produced liability identical to tolcapone across all carrier contexts (3.89 mM extra dopamine at low carrier), because it shares the same iron-chelating catechol group. μODE therefore predicts that entacapone drives the same tyrDC-mediated levodopa loss, and that mitigation must come from restoring luminal iron or introducing an iron-independent keystone rather than from substituting one COMT inhibitor for another.

**Figure 6:**
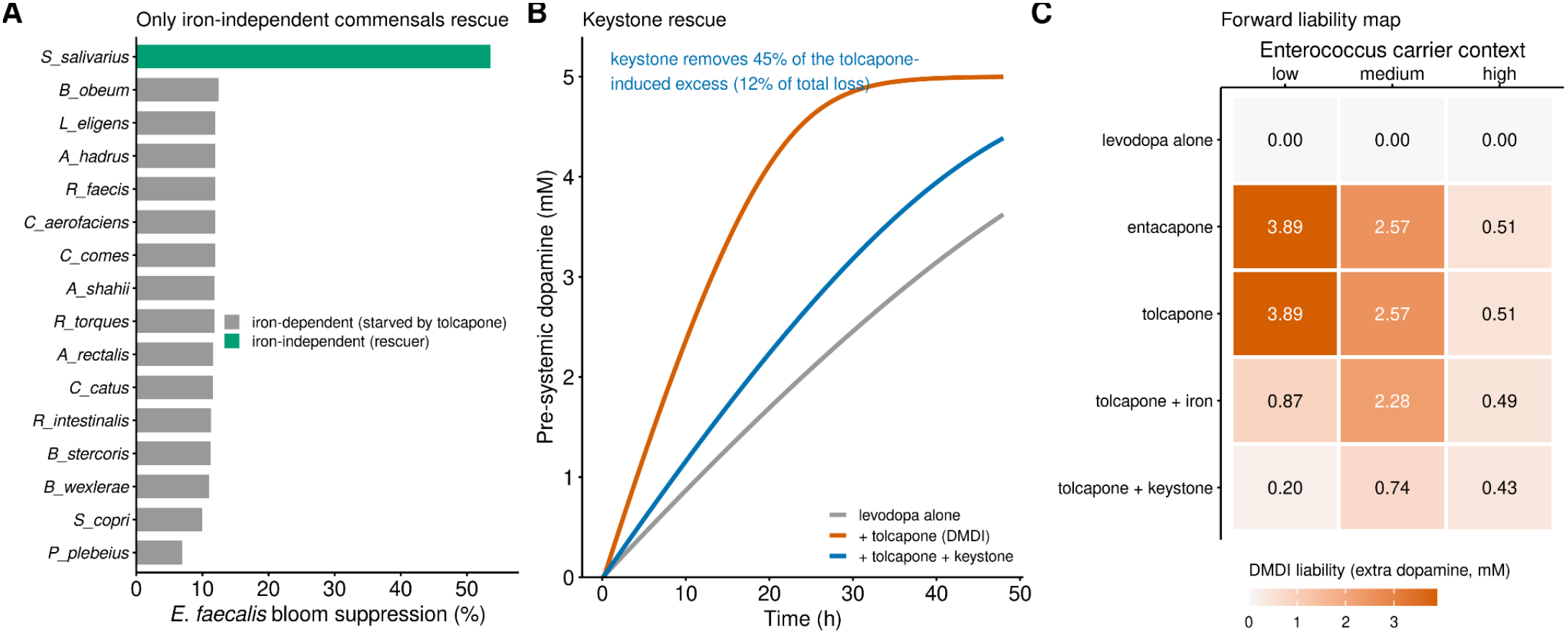
In silico consortium design nominates an iron-independent keystone that suppresses the levodopa-degrading bloom. Rational mitigation. Panel A – Rescue screen: 16 candidate commensals added to the DMDI community under +tolcapone. Rescue requires iron-independence — Streptococcus salivarius (Mn-using LAB, tyrDC-negative, grows faster than E. faecalis) suppresses the E. faecalis bloom 54% and cuts dopamine 12%, whereas all 15 iron-dependent commensals give ∼7-12% bloom suppression but only ∼0.1% dopamine reduction (tolcapone starves them too; why naive probiotics fail). Panel B – Keystone rescue trajectory: co-administering S. salivarius removes 45% of the tolcapone-induced excess dopamine (12% of total loss). Panel C – Forward liability map: drug/mitigation (levodopa alone / entacapone / tolcapone / +iron / +keystone) ✕ patient carrier context (low/med/high Enterococcus). Both nitrocatechol COMT inhibitors produce comparably high liability. Entacapone matches tolcapone (3.89, 2.57 and 0.51 mM extra dopamine at low, medium, and high carrier context, respectively), because the two drugs share the same catechol iron-chelating pharmacophore (entacapone Fe(III) pFe=19.3); iron supplementation and the iron-independent keystone progressively mitigate the liability, whereas switching to entacapone within the COMT-inhibitor class does not.

### The same framework reproduces digoxin inactivation and irinotecan reactivation

Finally, to demonstrate that this composable modeling approach is a generalized solution and not merely overfit to the levodopa-tolcapone axis, we applied the framework to two distinct, well-characterized classes of pharmacomicrobiome interactions (Figure 7).

**Figure 7:**
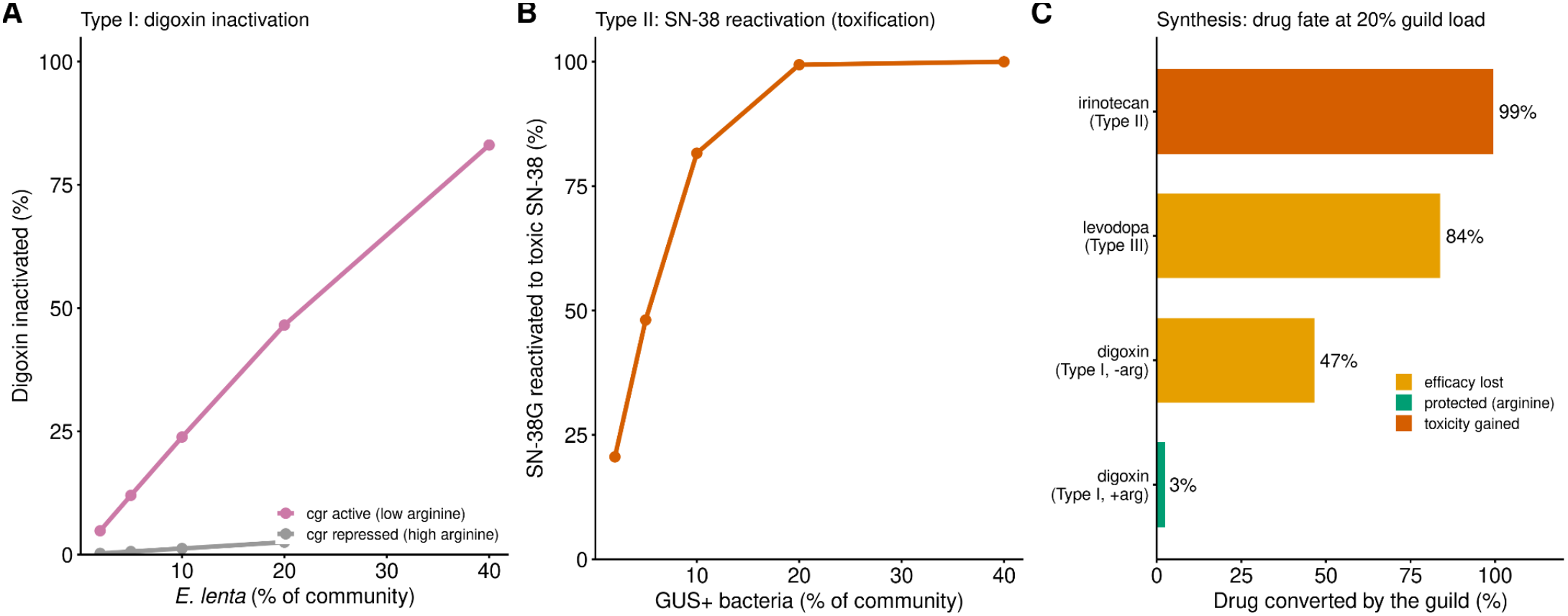
The same composable layer generalizes across the interaction taxonomy. Generalization on real gapseq GEMs, one drug-transform layer per type (guild + kinetics differ). Panel A – Type I — digoxin → (20R)-dihydrodigoxin by Eggerthella lenta Cgr2: inactivation rises with the E. lenta guild fraction (4.8% to 83.1% across a 2-40% abundance gradient) and is abolished by arginine (cgr operon repression, restricting inactivation to 0.2-5.2%; Haiser et al. 2013). Panel B – Type II — irinotecan SN-38G → toxic SN-38 by gut β-glucuronidase (GUS+ E. coli; Wallace et al. 2010): toxic-SN-38 formation rises with GUS+ abundance (20.6% to 100% across a 2-40% gradient). Panel C – Synthesis: predicted drug conversion at a physiological guild load across all types, coloured by clinical consequence. At 20% load, irinotecan toxification reaches 99%, levodopa efficacy loss reaches 84%, and digoxin efficacy loss reaches 47% (but is therapeutically protected at 3% via arginine supplementation).

First, we modeled a Type I interaction: the inactivation of the cardiac glycoside digoxin by the *cgr* operon of *Eggerthella lenta* ^61,62^. By parameterizing the layer with *cgr* kinetics and arginine-mediated repression logic, the framework accurately recovered the direction of digoxin depletion. Specifically, digoxin inactivation rose from 4.8% to 83.1% as the *E. lenta* guild fraction expanded from 2% to 40% of the community. Crucially, introducing arginine to simulate *cgr* operon repression effectively abolished this transformation, restricting inactivation to 0.2%–5.2%.

Second, we modeled a Type II interaction: the reactivation of the host-detoxified chemotherapeutic irinotecan (SN-38G to SN-38) by bacterial β-glucuronidases ^63–66^. The model correctly predicted the emergent toxification flux, with toxic SN-38 formation rising from 20.6% to 100% as GUS+ *E. coli* increased from 2% to 40%. For comparison, the Type III levodopa-to-dopamine transformation scaled from 10.3% to 99.7% across an equivalent 2% to 40% *E. faecalis* abundance gradient.

Synthesizing these effects at a physiological 20% guild load highlights the diverse clinical consequences of microbiome metabolism: near-total irinotecan toxicity (99% conversion) and severe levodopa efficacy loss (84% conversion), alongside moderate digoxin efficacy loss (47% inactivation) that can be therapeutically rescued via arginine supplementation (protected at 3% inactivation). These vignettes confirm that by framing drug metabolism as a discrete, composable kinetic layer, this architecture serves as a broadly applicable predictive tool across diverse pharmacological classes.

### Prospective prediction of an unreported entacapone-*Eggerthella lenta*-digoxin DMDI

Up to this point, our analyses have benchmarked single-drug transformations across 20 drugs and 74 strains ^1^, and reconstructed a known DMDI retrospectively. To test whether the same composable ecology layers can prospectively predict an unreported interaction, we examined the co-administration of an iron-chelating COMT inhibitor (entacapone or tolcapone) with digoxin in the clinically meaningful minority of Parkinson’s disease patients treated for concurrent atrial fibrillation or heart failure. We hypothesized that entacapone’s luminal iron sequestration would suppress *Eggerthella lenta* (the sole gut organism in which digoxin reduction to inactive dihydrodigoxin has been mechanistically characterized via the cardiac glycoside reductase Cgr2 ^61,63^) and thereby reduce microbial digoxin inactivation, raising systemic digoxin exposure.

Because the published literature contains no experimental answer on *E. lenta* iron dependence beyond a single KEGG annotation (*ele:Elen_2307*), we first sought direct empirical evidence by re-analyzing Pereira et al. 2024 ^60^, who incubated freshly collected human fecal samples *ex vivo* with entacapone to study iron sequestration but did not analyze *E. lenta* or mention digoxin. In that study, absolute taxon abundances were quantified by integrating total microbial cell counts with 16S rRNA gene amplicon sequencing, alongside shotgun metagenomic sequencing of the same fecal incubations to reconstruct metagenome-assembled genomes (MAGs) ^60^. By matching the 16S rRNA amplicon sequence variant *ASV_axp_gtf* from their *ex vivo* fecal incubations to the 16S rRNA sequence of MAG bin.871, a 100%-complete *E. lenta* genome recovered from their shotgun metagenome assembly, we obtained direct *ex vivo* community-level evidence of *E. lenta* sensitivity to iron chelation (Figure 8A). High-dose entacapone (entacapone-Hi, estimated colonic concentration 1,965 μM) suppressed *E. lenta* abundance by 27-fold and 29-fold across two independent experiments, whereas the non-chelating control drug loxapine produced a null effect (0.94-fold change). Iron supplementation partially rescued *E. lenta* growth by 3.75-fold (1mM Fe added back) and 5.93-fold (Fe-preloaded), whereas low-dose entacapone (entacapone-Low; 20 μM) shifted abundance 1.67-fold upward rather than downward.

**Figure 8:**
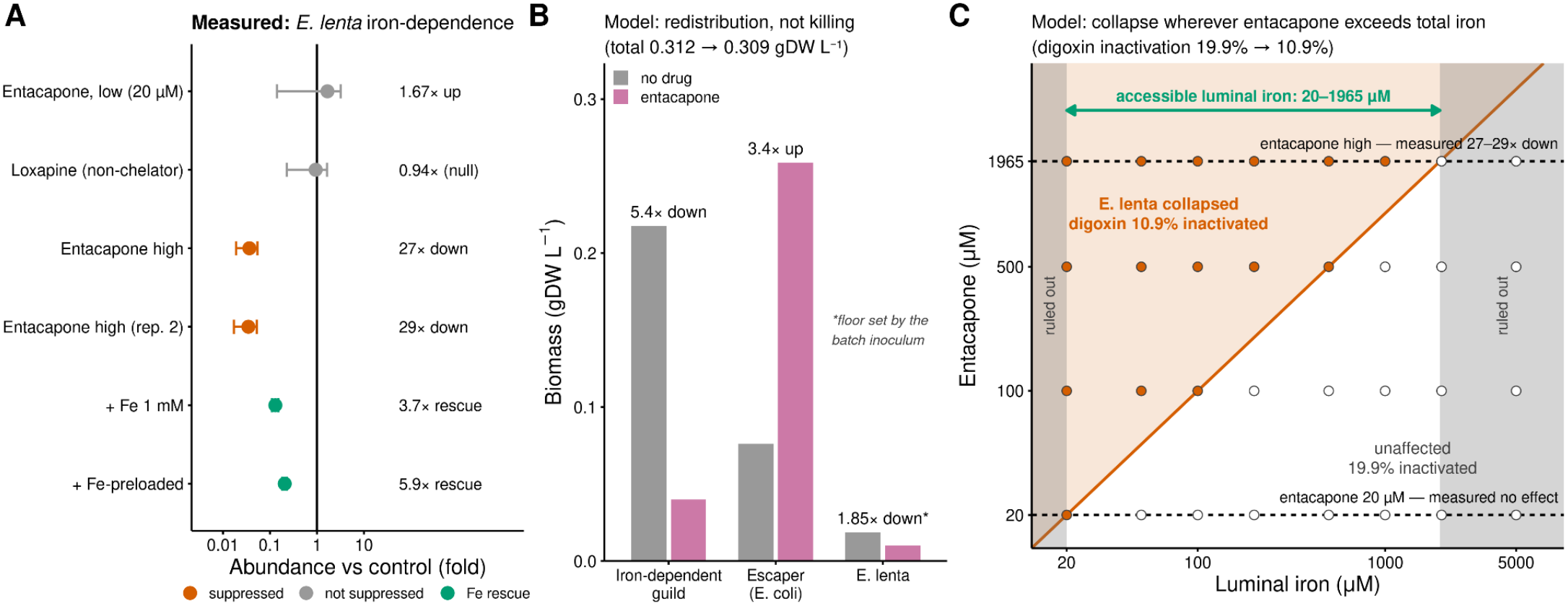
Prospective prediction of an entacapone-Eggerthella lenta-digoxin DMDI from measured iron-chelation sensitivity and three-guild community modeling. Panel A – Measured E. lenta fold-change (real experimental data, not model output), re-analyzed from the absolute abundance tables of Pereira et al. 2024 (ASV_axp_gtf mapped to 100%-complete MAG bin.871; log-scale, horizontal line at 1): entacapone-Hi suppresses E. lenta 27-fold and 29-fold across two independent experiments, whereas entacapone-Low (20 μM) shifts abundance 1.67-fold upward, the non-chelator control loxapine is null (0.94-fold), and iron supplementation partially rescues growth (3.75-fold with 1 mM Fe added back; 5.93-fold with Fe-preloaded entacapone). Absolute abundances are plotted because compositional relative abundances invert the apparent response of the iron-rescue arm; the DMSO+Fe control in the source dataset was anomalous (70-fold down, one near-zero replicate). Panel B – Three-guild community response in μODE: when chelation bites, the iron-dependent guild (including E. lenta) falls 5.5-fold from 0.218 to 0.040 gDW/L while the siderophore escaper E. coli (enterobactin pFe=49 ≫ entacapone pFe=19.3) rises 3.4- to 3.5-fold. The escaper release is emergent, not imposed by the layer, and matches Pereira et al.’s independently observed E. coli_D expansion. Panel C – The iron ✕ dose phase boundary across all 40 simulated configurations (points; filled = E. lenta collapsed). Because nitrocatechol–Fe chelation is 1:1 and the iron half-saturation constant (1 μM) lies far below every iron concentration considered, each configuration is effectively binary: either free iron is exhausted, E. lenta is arrested and digoxin inactivation falls from 19.9% to 10.9%, or at least 30 μM of free iron remains and there is no effect at all. The collapse boundary therefore tracks total iron rather than dose; even the highest dose leaves the organism untouched once total iron exceeds it. The two measured entacapone doses (dashed) consequently bracket microbiota-accessible luminal iron from both sides: 20 μM entacapone does not suppress E. lenta (Panel A), ruling out iron at or below 20 μM, while the high dose does suppress it, ruling out iron above that dose.

To propagate this perturbation in μODE with all parameters evidence-based (Supplementary Table S3), we structured the iron-competition layer into three guilds ^9,60^: (i) iron-dependent taxa without escape (*Bacteroidetes*, most *Clostridia*, and *E. lenta*), which collapse under chelation; (ii) siderophore escapers (*Enterobacteriaceae*), whose siderophore enterobactin (pFe=49 ^43^ ≫ pFe=19.3 ^59^) strips iron directly off the drug; and (iii) manganese-reliant, iron-independent escapers (*Lactobacillales*, including *E. faecalis* and *S. salivarius*). Iron chelation thus yields two winning guilds rather than one, independently supported by the *E. coli_D* expansion and *entB/fepA* mutant genetics observed by Pereira et al. 2024 (their Supplementary Table 19) ^60^. Crucially, guild membership is literature-derived rather than model-derived: tested directly, the genome-scale models of all four representative organisms, including the known Mn-reliant escaper *E. faecalis*, had near-identical μ(Fe) curves, and *E. lenta* appeared the least iron-demanding. This partition is nevertheless supported externally rather than by the reconstructions: in 26 *ex vivo* human faecal communities the two guilds separate under tolcapone in the predicted directions in every community, and not under its inactive metabolite (Figure 4E). When chelation bites in the community model (carrying capacity 0.3 gDW/L, iron half-saturation 1 μM, 1:1 nitrocatechol-Fe stoichiometry), the iron-dependent guild falls 5.5-fold from 0.218 to 0.040 gDW/L alongside *E. lenta* suppression, while *E. coli* rises 3.4- to 3.5-fold (Figure 8B). This escaper release is emergent, not imposed by the layer, and matches Pereira et al.’s independent observation.

The model also reproduces the measured dose threshold: entacapone-Low (20 μM) does not collapse *E. lenta*, while higher doses do (Figure 8C), a discriminating quantitative result that a naive monotonic dose-response model gets wrong. Critically, this forces microbiota-accessible luminal iron above 20 μM, because at 20 μM total iron with 1:1 chelation, the model predicts complete depletion already at the low dose, which the measured 1.67-fold increase contradicts. This refines the representative 20 μM value used in the tolcapone reconstruction (Table 1), which was taken from general luminal-iron estimates rather than constrained by taxa; the sensitivity sweep spanning 10-40 μM (Supplementary Figure S2) confirms the direction of that interaction is unchanged across this range.

Propagating this *E. lenta* collapse through Cgr2 yields a mechanistic prediction that is unvalidated and awaits experimental test: entacapone (or tolcapone) co-administration reduces Cgr2-mediated digoxin inactivation and raises digoxin exposure. Because the model propagates a measured 27- to 29-fold collapse rather than deriving it, and consistent with our benchmark showing magnitude prediction is at chance (Spearman ρ=-0.043; Figure 3B), we report direction only. Mechanistically, this interaction is iron-gated twice: via *E. lenta* cell number and via active Cgr2 enzyme per cell. Cgr2 is an oxygen-sensitive reductase strictly specific to digoxin and other cardenolides, with no redundant route and repressed by arginine ^61^, that requires FAD and at least one [4Fe-4S] cluster ^63^. Direct evidence in Koppel et al. 2018 includes an oxygen-sensitive UV-Vis feature near 400 nm that increased upon [Fe-S] cluster reconstitution and a [4Fe-4S]^1+^ EPR signal after dithionite reduction, supporting a mechanism in which the reduced cluster transfers two electrons to FAD to generate FADH^-^ for hydride transfer to the digoxin lactone ring ^63^. Without iron, functional Cgr2 cannot assemble; activity should therefore fall at least as steeply as abundance, making abundance-based estimates conservative. Furthermore, Cgr2’s Fe-S binding motifs are non-canonical and could not be predicted computationally ^63^, independently corroborating why pathway iron dependence cannot be recovered from genome annotation. Because Cgr2 occurs only in a subset of *E. lenta* strains (>95% amino-acid identity where present ^63^), this predicted interaction applies only to Cgr2 carriers, aligning with our personalized-platform framing.

Finally, while this interaction timescale has not been looked for or observed clinically, its onset follows analytically from the intestinal washout term rather than from a dynamic simulation. Under iron starvation sufficient to arrest growth (μ=0), biomass follows *dX/dt = -D*ᐧ*X*, where *D* is the washout rate set by intestinal transit, reaching the measured 27-fold *E. lenta* suppression at *t = ln(27)/D*: 11.0 days at *D* = 0.0125 h^-1^ (80 h turnover), 5.5 days at *D* = 0.025 h^-1^ (40 h turnover), and 2.7 days at *D* = 0.05 h^-1^ (20 h turnover). Across human colonic transit times (∼12-48 h), and because biologically residual growth is nonzero (μ>0), these elementary transit-removal values set a lower-bound maturation time on the order of a week (roughly 3-11 days). Because standard drug-drug interaction surveillance monitors pharmacokinetic hours, an interaction that develops over a week is structurally invisible to acute monitoring and would present as unexplained late-onset digoxin toxicity in a patient stable on digoxin who has just started entacapone.

## DISCUSSION

The DMDI is fundamentally an emergent property of drug-induced competitive release. Our work demonstrates that clinical pharmacology must look beyond single-organism enzymatic profiling to the dynamic ecosystem context. A drug’s fate is determined not just by the presence of a transforming gene, but by the complex web of carrying capacities and nutrient constraints that govern the community. In the case of the tolcapone-levodopa interaction, the off-target iron sequestration behaves as a potent remodeling agent, highlighting how non-antibiotic drugs inadvertently reshape microbiome stoichiometry.

Whereas the iron-sequestration activity of individual COMT inhibitors has been reported experimentally, our contribution is the *in silico* reconstruction of the coupled two-drug cascade (iron sequestration → competitive release of tyrDC+ *E. faecalis* → increased pre-systemic levodopa decarboxylation) and the resulting testable prediction that entacapone, not only tolcapone, elevates this liability.

The clinical relevance of the described DMDI-driven levodopa bioavailability changes lies in revisiting co-prescription strategies with COMT inhibitors. In combination, these agents are intended to manage treatment-related motor complications and shorten off-time, and are typically accompanied by a reduction in levodopa equivalent daily dose, in part to limit levodopa-induced dyskinesia ^67^. This benefit is limited in time, and the eventual need for levodopa dose escalation as the disease advances is commonly treated as a sign of clinical progression ^68^. Our findings suggest that COMT inhibitors may alter the microbiome context in which levodopa is absorbed, and that the need for levodopa dose escalation may partly reflect self-reinforcing effects of the gut microbiome rather than progression itself. The threshold behavior of the interaction (Figure 4D) gives this a direct clinical reading. Because the microbial contribution is not graded but switches on once chelation drives free iron below the commensals’ requirement, two patients on neighbouring COMT-inhibitor doses can fall on opposite sides of the switch and show disproportionate differences in effective levodopa exposure. A discontinuity of this kind is a candidate ecological contributor to the well-recognized difficulty of titrating levodopa in Parkinson’s disease, where the dose-response relationship is notoriously non-linear both between individuals and within the same patient over time. The distinction matters because the gut community is an emerging modulating factor for motor symptoms in PD: prebiotic and faecal transplantation approaches have already been explored in this context, including one trial reporting improved off-medication motor scores at 12 months ^69–71^. This limited evidence prompts further investigations, as the effects of these interventions on levodopa bioavailability and, therefore, treatment approaches and outcomes, currently remain untested. Together, this information could guide clinicians to select the most appropriate therapeutic approaches and adapt treatment strategies.

In the context of microbiome-targeted interventions, our nomination of *S. salivarius* as a mitigating keystone should be viewed as a mechanistic proof of concept rather than a ready-to-deploy probiotic. Because *S. salivarius* is primarily an oral commensal that transits into the lower gastrointestinal tract, its capacity to engraft, persist, and maintain metabolic bioactivity in the small intestine or colon remains to be validated experimentally. The screen’s primary translational takeaway is the trait profile required for mitigation-functional iron independence, absence of tyrDC, and rapid growth under luminal nutrient constraints, which can guide the selection of gut-adapted *Lactobacillales* candidates.

A significant strength of µODE is its ability to turn a known dFBA bias (i.e., competitive exclusion) into a biological advantage. While well-mixed FBA can over-predict extinction in food-replete environments, this exact mathematical behavior perfectly captures the zero-sum dynamics required to simulate drug-induced competitive release under resource starvation.

However, this framework also defines its own operational envelope: it reliably predicts mechanism, direction, and relative liability, but predicting precise serum pharmacokinetics or absolute host bioavailability remains strictly out of scope, due to the exclusion of host absorption compartments and the well-mixed assumption. Likewise, our drug-transform layer tracks primary levodopa decarboxylation to dopamine without modeling downstream microbial catabolism of dopamine (such as dehydroxylation to m-tyramine by *E. lenta*). While downstream conversion would alter steady-state luminal dopamine concentrations *in vivo*, it does not reverse the pre-systemic depletion of parent levodopa.

A methodological caution follows from this comparison. The K18933 gene family is annotated in KEGG as “tyrosine decarboxylase / aspartate 1-decarboxylase” and was reported as elevated in PD by Wallen et al. 2022 (FC=1.57, 95% CI=1.3-1.9, FDR=3✕10^-4^), who inferred that it could limit dopamine production by removing tyrosine. However, K18933 belongs to KEGG module M00935 (methanofuran biosynthesis) and is the archaeal enzyme. In the same cohort it tracks *Methanobrevibacter smithii* (ρ=+0.88) rather than *Enterococcus* (ρ=+0.02), and *M. smithii* is itself reported as PD-enriched in that study. Reports of elevated “tyrosine decarboxylase” in PD metagenomes may therefore partly reflect methanogen abundance rather than bacterial levodopa decarboxylation; the bacterial enzyme (K22330) was not detectable at this sequencing depth.

Predicting the entacapone-*E. lenta*-digoxin interaction prospectively illustrates how mechanistic triage applies when clinical risk is driven by therapeutic index rather than prevalence. Although no published study has quantified digoxin use in PD, component prevalences indicate co-prescription affects a clinically meaningful minority of PD: atrial fibrillation (AF) rises from 6.4% (ages 65-69) to 28.5% (ages 85+) ^72^ (9.0% at 80+ in ATRIA ^73^), and heart failure (HF) affects ∼11.8% at ages 65+ (with AF in 13-27%, and up to ∼50% in advanced HF). While two-decade-old studies of small long-term care cohorts with HF reported 32% (Canada) ^74^ and 42% (US Medicare discharge) ^75^ digoxin use, registry data show HF digoxin prescribing declined from 33.1% (2005) to 10.7% (2014) ^76^ alongside guidelines discouraging digoxin initiation for AF alone in the elderly; entacapone persistence likewise conflicts across cohorts, from 59% 1-year completion (41% dropout) ^77^ and 56% (122/222) discontinuation by ∼3 years ^78^ to a ∼6-year median duration in a French expert-center cohort (NS Park) ^79^. Importantly, because the Cgr2 gene is carried by only a subset of *E. lenta* strains, this predicted interaction applies specifically to patients colonized by Cgr2^+^ strains rather than to all *E. lenta* carriers, underscoring that clinical risk stratification requires gene- or strain-resolved metagenomics rather than species-level abundance alone. Nevertheless, this prediction matters on four axes independent of population size: (i) digoxin’s narrow therapeutic index means small exposure increases cause severe toxicity; (ii) it establishes a general mechanism class, any iron-chelating drug paired with any drug transformed by an iron-cofactored microbial enzyme; (iii) prospective prediction rather than retrospective reconstruction validates the discovery workflow; and (iv) it is cheaply falsifiable by measuring dihydrodigoxin in Cgr2^+^ *E. lenta* culture ± entacapone ± Fe under defined low-arginine conditions, where lack of entacapone suppression or iron rescue would falsify the mechanism. The arginine condition is not incidental: because arginine represses the cgr operon, dietary protein acts as a second, independent modifier of this interaction in the same direction as entacapone (both reduce Cgr2-mediated inactivation and therefore raise digoxin exposure) and arginine-replete rich media are the most likely reason the pairing is undetectable in large-scale depletion screens (Figure 2D). Equally, because GEMs fail to capture taxon-specific iron demand or non-canonical [Fe-S] cofactors, iron-guild membership remains literature-derived rather than model-derived; its validation is therefore empirical, resting on the measured guild separation in *ex vivo* communities (Figure 4E) rather than on the reconstructions themselves. The bracketing of microbiota-accessible luminal iron that follows from the two measured entacapone doses (Figure 8C) has not previously been stated, and the two bounds are not equally firm: the lower bound rests directly on a measured non-response at 20 μM, whereas the upper bound inherits the uncertainty of the estimated colonic entacapone concentration. The sharpness of the predicted boundary is likewise an artifact of treating chelation as stoichiometric depletion rather than as an equilibrium; the position of the threshold is therefore the claim being made, not its steepness.

These findings place the gut at the intersection of two lines of evidence in PD. Experimental and epidemiological work supports enteric initiation of α-synuclein pathology with retrograde propagation along the vagus ^80^, while clinical pharmacology has established the same organ as a determinant of levodopa response ^30,81^. By adding evidence that a co-prescribed drug, such as COMT inhibitors, can reshape the microbial community determining levodopa availability, our results identify the gut not only as a relevant site of disease origin but as an active and pharmacologically modifiable determinant of treatment response.

Ultimately, predicting multidrug-microbiome interactions entirely from wet-lab assays is mathematically impossible given the combinatorial explosion of co-prescriptions. By translating known mechanisms and static metagenomes into dynamic liability scores, mechanistic community modeling establishes a vital triage layer for clinical pharmacomicrobiomics.

This approach enables the rational prioritization of co-prescription risk, the design of precision mitigation strategies, and seeds the future development of genome-scale, personalized polypharmacy models.

## ACKNOWLEDGMENTS

We acknowledge the use of Large Language Models (Google’s Gemini 3.1 Pro) to enhance the clarity and readability of this manuscript. The AI assistance was strictly limited to text editing, including sentence restructuring and vocabulary suggestions. We also acknowledge the use of Claude Code powered by Opus 5 to assist with the implementation of μODE. The AI played no role in data analysis, research design, or the interpretation of results; all conclusions and insights remain entirely those of the authors.

## AUTHOR CONTRIBUTIONS

FC conceived the study, designed and implemented the μODE framework, executed all dynamic community simulations, molecular dynamics runs, data analyses, and visualizations, and wrote the initial draft of the manuscript. BR, JJ, and NK assisted with the molecular mechanics setup, substrate-binding energetics, and chemical parameterization of nitrocatechol-iron chelation. MI, HMCS, and IFM assisted with the clinical framing of Parkinson’s disease pharmacotherapy, and provided feedback on patient cohort stratification and co-prescription risk assessment. JC advised on gut microbial ecology and the biological interpretation of the dynamic community simulations. DB supervised the research, guided the overall research direction, and provided continuous feedback throughout the study. All authors contributed in revising the manuscript and approved the final version.

## METHODS

### Composable dynamic-FBA community model and ecology layers

To simulate the interactions between pharmacological agents and the gut microbiome, we utilized μODE, a static-optimization dFBA framework for multi-kingdom microbial communities. In this architecture, community members are represented by genome-scale metabolic models (GEMs) that share a common extracellular metabolite pool. At each time integration step, individual FBA problems are solved to determine growth and metabolite exchange rates based strictly on genome-derived stoichiometry. The system’s dynamics are governed by a composable ecology layer, which modifies per-cell rates (e.g., growth, uptake, secretion, and death) as a function of the community state, the metabolite pool, and time.

Let *X*_i_(*t*) be the biomass of community member *i* and *M*(*t*) the shared extracellular metabolite pool. Each layer contributes a multiplicative growth factor *g_i_* ∈ [0, 1] applied to member *i*’s FBA-derived growth rate, and/or source/sink terms on metabolite pools; stacked layers combine multiplicatively on growth and additively on fluxes.

<u>(1) drug-transform layer:</u> Converts a parent-drug pool *P* into a product pool *Q* (pools external to the GEMs) via a Michaelis–Menten, biomass-weighted flux over an enzyme-defined guild ξ:

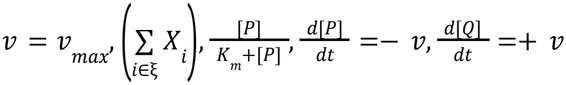

Guild membership is assigned from EC/proteome annotation; *K_m_* and *v_max_* are set from measured enzyme kinetics. The same layer is instantiated for TyrDC (levodopa→dopamine), Cgr2 (digoxin→dihydrodigoxin), and β-glucuronidase (SN-38-glucuronide→SN-38).

<u>(2)  iron-competition layer:</u> Models a nitro-catechol COMT inhibitor’s off-target iron sequestration. Free luminal iron follows

*Fe*(*t*) = *max* (0, *Fe*_tot_ − *cD*(*t*)), where *D*(*t*) is the drug concentration under a pharmacokinetic dosing schedule *D(t) = ∑_k_ D_0_e^−λ(t−t_k_)^*, λ = *ln*2/*t_1/2_* and *c* the chelation stoichiometry. Iron-dependent members grow at a Monod factor *g_i_* = *Fe*(*t*)/(*K*_s_ + *Fe*(*t*)); iron-independent, Mn-reliant members (e.g. *E. faecalis*) are exempt (*g_i_* = 1). Grounding: bacteria require ∼0.3–4 µM Fe (*K_s_* ≈ 1 µ*M*), luminal Fe is tens of µM (*Fe_tot_* = 20 µ*M*), tolcapone chelates Fe ∼1:1 (*c* = 1), *t*_1/2_ = 6ℎ.

<u>(3) shared-carrying-capacity layer:</u> Imposes a finite total gut-luminal biomass, so members compete for a bounded niche: *g_i_ = max(0,1 − ∑_j_ X_j_/K)* for all *i*, with *K* = 0. 3 *gDW L^-1^* (small-intestinal load ∼10^8^-10^9^ CFU mL^-1^).

Stacking these layers (1, 2, and 3) reproduces the interaction mechanistically: tolcapone chelates iron (2), starving the iron-dependent commensals; the freed carrying capacity (3) is filled by the iron-independent, TyrDC+ *E. faecalis* (competitive release) whose expanded biomass drives higher levodopa→dopamine flux through the transform layer (1).

### Classical molecular dynamics simulations

Three-dimensional structures of L-DOPA, L-tyrosine, and the pyridoxal-5’-phosphate (PLP) cofactor were retrieved from PubChem and prepared (protonation state, 3D embedding) with RDKit and Open Babel ^82^. Small molecules were parameterized with the second-generation General Amber Force Field (GAFF2) using *antechamber*, with AM1-BCC partial charges (AmberTools).

#### TyrDC substrate binding (L-DOPA vs L-tyrosine)

The *Enterococcus faecalis* tyrosine decarboxylase structure (PDB 5HSJ, homodimer with bound PLP) was used as a receptor, with the PLP cofactor retained in the active site. L-tyrosine and L-DOPA were docked into the PLP-proximal active site with AutoDock Vina ^83^ (L-DOPA −6.0, L-tyrosine −5.8 kcal mol^-1^), and the top-ranked poses were solvated in a TIP3P truncated-octahedral box (∼117,000 atoms) and neutralized with Na^+^ using *tleap* (Amber ff19SB protein force field, GAFF2 ligands). After energy minimization, the systems were equilibrated under NVT (100 ps) and NPT (200 ps; Monte Carlo barostat, 1 bar, 300 K) ensembles and propagated by 10 ns of production classical molecular dynamics (LangevinMiddle integrator, 2 fs time step, hydrogen-bond constraints, particle-mesh Ewald electrostatics, 1.0 nm cutoff) in OpenMM ^84^ on NVIDIA A100 GPUs. The relative substrate binding free energies, Δ*G*_bind(L-DOPA) and Δ*G*_bind(L-tyrosine), were estimated by single-trajectory MM-GBSA (MMPBSA.py, igb=5, 0.15 M salt) over 50 evenly spaced frames, without a configurational-entropy term and therefore used for relative comparison. Trajectories were analyzed with *cpptraj* and MDAnalysis ^85,86^. This rationalizes the enzyme’s promiscuity toward levodopa and its ∼5-fold preference for the native substrate, providing a molecular rationale for the Michaelis constant (K_m_ = 1.5 mM) used in the drug-transform layer.

#### Iron chelation (tolcapone/entacapone-Fe)

The relative iron-sequestration potency of the nitrocatechol COMT inhibitors was set from experimental data: tolcapone (PubChem CID 4659569) and entacapone (CID 5281081) share the catechol iron-coordinating group and comparable acidity, and entacapone forms a high-affinity ferric complex (Fe(III) pFe = 19.3). The two drugs were therefore assigned equal chelation potency in the iron-competition layer.

### Genome-scale reconstructions and enzyme-guild assignment from annotations

Bacterial strains and species were represented using genome-scale metabolic reconstructions derived from established pipelines (gapseq and CarveMe) ^87,88^ and curated repositories (AGORA2) ^89,90^. Rather than manually asserting the capacity to metabolize a drug, transforming-enzyme guilds (e.g., tyrDC, *cgr*, and β-glucuronidases) were systematically assigned based on proteomic or Enzyme Commission (EC) annotations from the isolate genomes. Detailed provenance for all GEMs is provided in Supplementary Table S1.

### Parameterizing drug antibacterial activity and transformation kinetics from measured inputs

Crucially, this computational framework integrates known, experimentally determined mechanisms. To model tolcapone’s specific pharmacodynamics, we introduced an iron-competition layer coupled with a shared-carrying-capacity layer. Tolcapone’s nitro-catechol structure was modeled as a direct chelator of luminal iron, reducing the biologically available free iron pool (*Fe_total_* = 20 µM; chelation stoichiometry from experimental Fe(III) stability data). Iron-dependent commensals require iron above a Monod saturation constant (*K_s_* = 1 µM); when free iron drops below this threshold, growth halts. The shared-carrying-capacity layer enforces a global spatial limit (K = 0.3 gDW/L), creating zero-sum competition. The drug-transformation kinetic parameters (*K_m_* and *v_max_*) were directly parameterized from published in vitro enzymatic assays.

### Defined-consortium and metagenome-seeded community construction

For the mechanistic reconstruction of the tolcapone-levodopa DMDI, we constructed an in silico defined consortium mirroring ex vivo conditions. This comprised the tyrDC+ strain Enterococcus faecalis and five representative iron-dependent gut commensals. For the translational application, baseline communities were seeded with species relative abundances derived from pre-treatment gut metagenomes of 724 Parkinson’s disease patients and healthy controls. Simulations were run on defined in silico media, with dosing schedules matched to standard clinical regimens.

### A public benchmark of drug-metabolism direction across characterized drug-microbe pairs

To validate the generalizability of the drug-transform layer, we compiled a public benchmarking dataset leveraging large-scale in vitro drug-depletion matrices. The benchmark included 1,480 drug-microbe pairs with a characterized transforming enzyme (Supplementary Table S2). Model predictions were evaluated using the AUROC curve to classify the fundamental direction of metabolism. The null was constructed by randomly permuting the species labels on the enzyme-homology side, which breaks the genotype-phenotype link while preserving both the enzyme-carriage and the measured-depletion marginals; 200 permutations gave a mean AUROC of 0.555 with a 2.5–97.5th percentile interval of 0.505–0.605. This guild-shuffle null is the baseline reported throughout. Spearman’s ρ is explicitly reported as the framework’s predictive limit due to inherent dFBA flux-routing degeneracies.

### Patient stratification and *in silico* mitigation screen

For patient cohort stratification, a “liability score” was defined as the total integrated microbial transformation flux calculated over a standard clinical dosing window. The predictive added value of the dynamic framework was quantified by comparing its patient stratification capabilities against a static marker: baseline HUMAnN abundance (CPM) of the K18933 gene family, annotated in KEGG as “tyrosine decarboxylase / aspartate 1-decarboxylase” (*mfnA*, *adc*). We note that K18933 is assigned to KEGG module M00935 (methanofuran biosynthesis) and corresponds to the archaeal enzyme; the bacterial tyrosine decarboxylase of *Enterococcus faecalis* (efa:EF0634) is K22330, which was not detected in this dataset. Across the 724 samples, K18933 abundance correlates with *Methanobrevibacter smithii* (Spearman ρ=+0.88, n=724, p<2✕10^-16^) and not with *Enterococcus* (Spearman ρ=+0.02, p=0.61). K18933 is therefore used here as the gene-family marker reported in PD metagenomics, not as a validated tyrDC assay. For the rational mitigation screen, an in silico library of 16 gut commensals was iteratively introduced to identify keystones capable of therapeutically suppressing the drug-induced competitive release of *E. faecalis*.

### Prospective entacapone-*Eggerthella lenta*-digoxin DMDI and analytic onset timescale

To evaluate prospective DMDI discovery with all parameters evidence-based (Supplementary Table S3), empirical *E. lenta* responses to entacapone were extracted from the supplementary tables of Pereira et al. 2024 ^60^ by mapping the amplicon sequence variant *ASV_axp_gtf* to its 100%-complete MAG bin.871 across entacapone-Hi (estimated colonic concentration 1,965 µM), entacapone-Low (20 µM), non-chelator control (loxapine), and iron-rescue (1 mM exogenous Fe and Fe-preloaded) arms. Absolute abundances were used because compositional relative abundances invert the apparent response of the iron-rescue arm. In µODE (carrying capacity *K*=0.3 gDW/L, iron half-saturation *K_s_*=1 µM, 1:1 nitrocatechol-Fe stoichiometry), the iron-competition layer was expanded into three literature-derived guilds: (i) iron-dependent taxa without escape (*Bacteroidetes*, most *Clostridia*, and *E. lenta*), (ii) siderophore escapers (*Enterobacteriaceae*, where enterobactin pFe=49 ^43^ ≫ entacapone pFe=19.3 ^59^), and (iii) manganese-reliant escapers (*Lactobacillales*). Guild assignment was declared as literature-derived because direct testing of the underlying GEMs yielded near-identical µ(Fe) curves across all four representative taxa and ranked *E. lenta* backwards as the least iron-demanding organism. The lower bound on microbiota-accessible luminal iron (>20 µM) was constrained directly from the measured absence of *E. lenta* suppression at 20 µM entacapone-Low under 1:1 chelation, and directional digoxin conversion was propagated through the [4Fe-4S]- and FAD-dependent Cgr2 transformation layer ^61,63^. Finally, the lower-bound interaction onset timescale was derived analytically from the intestinal transit washout term rather than dynamic simulation: under iron-starvation growth arrest (µ=0), biomass decays as *dX/dt = -D*ᐧ*X*, reaching the measured 27-fold *E. lenta* suppression at *t*=ln(27)/*D* across representative colonic washout rates *D* ∈ {0.0125, 0.025, 0.05} h^-1^ (80, 40, and 20 h turnover; human colonic transit ∼12-48 h).

## CODE AVAILABILITY

μODE v0.1.0 is open-source software released under the MIT license and freely available on GitHub at https://github.com/cumbof/muODE.

## DATA AVAILABILITY

All data needed to reproduce the figures, tables, and analyses in this study are deposited in a public Zenodo archive at https://doi.org/10.5281/zenodo.24208757. The archive contains the processed data underlying every main and supplementary figures, the R scripts that generate them, the upstream simulation and analysis code, the 23 genome-scale metabolic models used, and the manuscript tables in machine-readable form.

This study re-analyses previously published data, which remain available from their original sources. The anaerobic drug-strain depletion screen is from Zimmermann et al. 2019 ^1^, with raw sequencing in ENA under accession PRJEB31790 and metabolomics in MetaboLights under MTBLS896; the depletion, drug, strain, and enzyme tables re-used here are redistributed in the Zenodo archive.

The *ex vivo* human faecal entacapone incubations are from Pereira et al. 2024 ^60^; the *Eggerthella lenta* absolute-abundance values re-analyzed in Figure 8 and Supplementary Table S3 were extracted from that paper’s supplementary tables and are provided in the archive, together with the source workbook.

The Parkinson’s disease gut metagenome cohort is from Wallen et al. 2022 ^31^, with raw shotgun sequencing in the NCBI Sequence Read Archive ^91^ under BioProject PRJNA834801.

Structures and sequences used are publicly available: the *Enterococcus faecalis* tyrosine decarboxylase structure from the Protein Data Bank (PDB 5HSJ); tolcapone (CID 4659569), entacapone (CID 5281081), L-DOPA, L-tyrosine, and pyridoxal-5’-phosphate from PubChem; the *Eggerthella lenta* APC055-529-1D genome from NCBI (NZ_CP089331.1); and the characterized Cgr1 and Cgr2 proteins from UniProt (C8WLM0 and C8WLM1). Genome-scale metabolic models were reconstructed with gapseq v2.1.0 and are included in the archive as gzipped SBML.

Molecular dynamics trajectories and phylogenetic reconstruction intermediates are both regenerable from the pipeline scripts included in the archive and are available from the corresponding author on request.

