## Supplementary for "Mechanistic community modeling reconstructs and predicts drug-microbiome-drug interactions in the human gut"

### SUPPLEMENTARY MATERIAL

#### SUPPLEMENTARY FIGURES

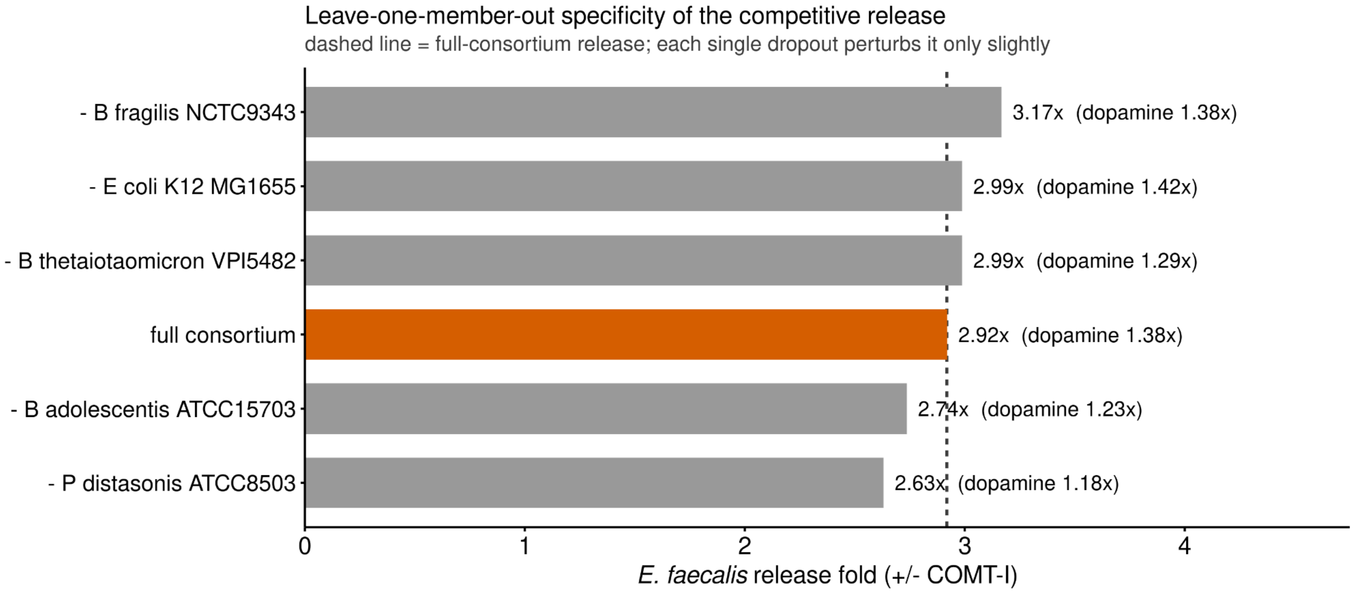


**Figure S1:** Leave-one-member-out analysis established that the tolcapone-induced competitive release is a generic property of the iron-dependent competitor pool, not a single keystone commensal. To test the ecological specificity of the competitive-release mechanism underlying the DMDI, each iron-dependent commensal was iteratively removed from the defined Figure 4 consortium (*E. faecalis* V583 plus five iron-dependent commensals: *Bacteroides thetaiotaomicron* VPI-5482, *Escherichia coli* K-12 MG 1655, *Bacteroides fragilis* NCTC 9343, *Parabacteroides distasonis* ATCC 8503, and *Bifidobacterium adolescentis* ATCC 15703), and both arms (-COMT-I / +COMT-I) were re-simulated with the identical, evidence-based iron mechanism (iron-competition + shared-carrying-capacity + drug-transform layers; Methods). Bars show the emergent *E. faecalis* release fold (+COMT-I ÷ -COMT-I endpoint biomass), with the corresponding pre-systemic levodopa→dopamine fold in parentheses; the dashed line marks the full-consortium release (2.92x, orange). Removing any single commensal perturbs the release only modestly (range 2.63x-3.17x; dopamine fold 1.18x-1.42x): dropping a strong competitor for the tolcapone-freed niche (e.g., *B. fragilis*) marginally increases the release, whereas dropping a weaker one (e.g., *P. distasonis*) marginally decreases it, with no single member abolishing the effect. Thus the competitive release is driven by the aggregate iron-dependent competitor load that vacates the shared carrying capacity when tolcapone chelates iron, rather than by an idiosyncratic pairwise interaction with one species, supporting the generality of the mechanism and its robustness to community composition.

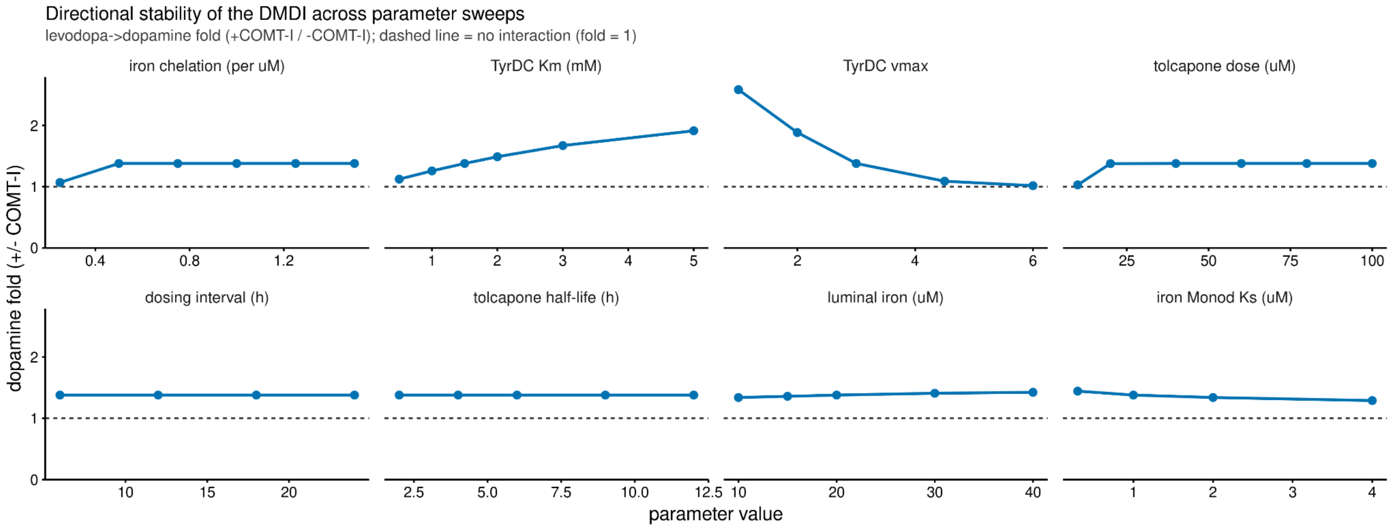


**Figure S2:** Parameter sensitivity sweep demonstrates the directional stability of the tolcapone-levodopa DMDI.

Robustness analysis of the predicted drug-microbiome-drug interaction. Each panel shows the emergent pre-systemic levodopa→dopamine fold-change (+COMT-I ÷ -COMT-I endpoint dopamine) as a single parameter is swept across a broad range while all others are held at baseline (Methods). Parameters tested: the iron-chelation strength of the COMT inhibitor (0.25-1.5 µM Fe bound per µM tolcapone), the tyrDC enzyme affinity (Km 0.5-5 mM) and turnover (vmax 1-6), the tolcapone half-life/washout (2-12 h), the luminal free-iron concentration (10-40 µM), and the commensal iron Monod half-saturation constant (Ks 0.3-4 µM). Across every parameter and every value the fold remains >1 (dashed line = no interaction; global range 1.02-2.58): the +COMT-I arm always produces more microbial dopamine than levodopa alone. The direction is therefore stable throughout, confirming the interaction is not an artifact of the representative kinetic parameters. The effect only approaches fold = 1 in limiting regimens (very high vmax, where baseline conversion already saturates, or sub-threshold tolcapone dose/chelation, where too little iron is sequestered to starve the commensals) and is essentially invariant to dosing schedule and half-life. The effect magnitude scales as expected (larger under stronger chelation and lower baseline conversion) while its sign never inverts.

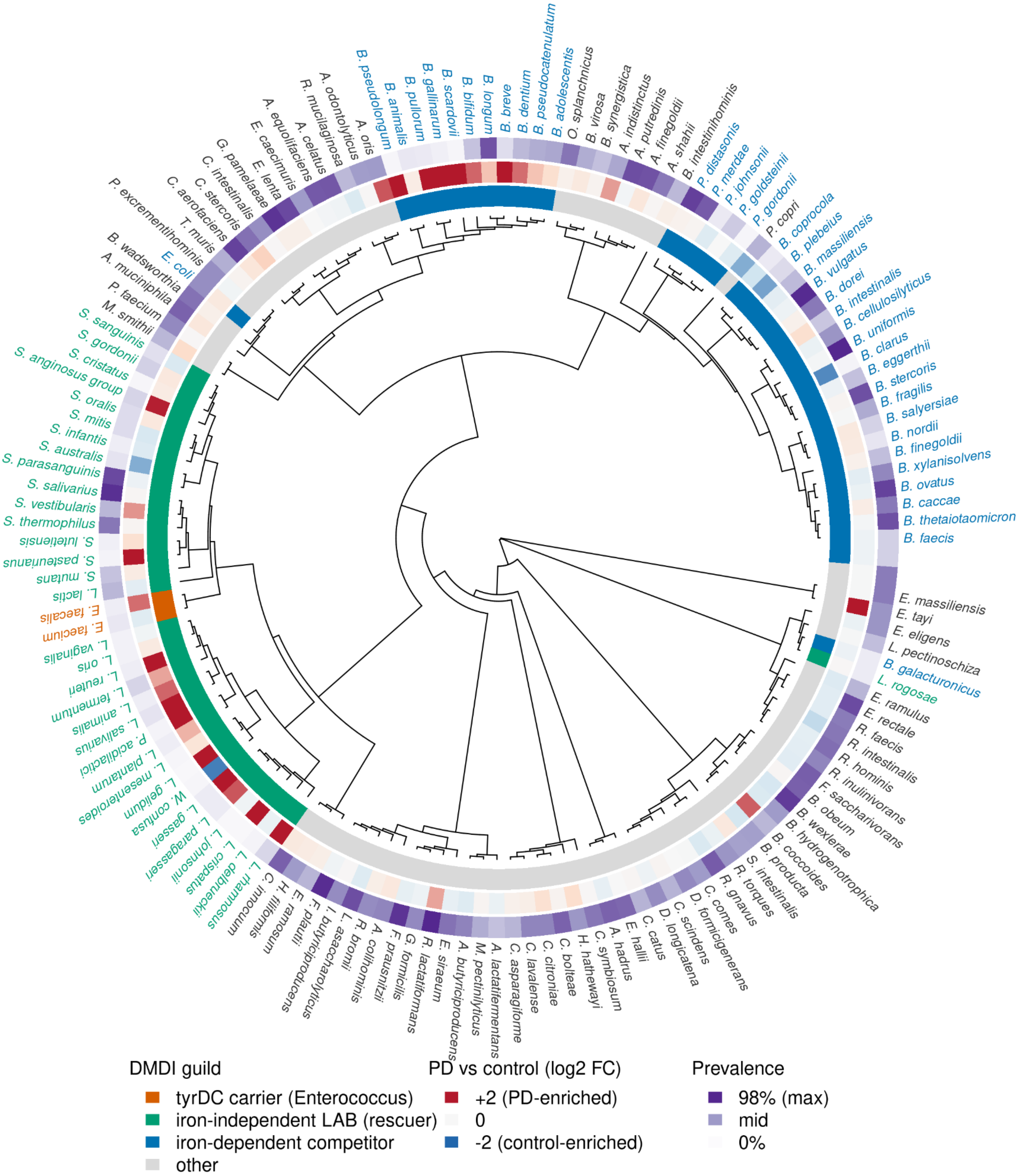


**Figure S3:** The tolcapone-levodopa DMDI is phylogenetically structured across the Parkinson’s disease cohort. Cladogram (topology only; branch lengths not to scale) of the 147 gut bacterial species detected in the Wallen et al. 2022 PD gut-metagenome cohort, inferred with PhyloPhlAn (proteome mode; FastTree). Tip labels and the innermost ring are colored by DMDI guild: the tyrDC+ carrier *Enterococcus* (orange), iron-independent lactic-acid-bacteria rescuers (green), iron-dependent commensal competitors susceptible to tolcapone’s off-target iron sequestration (blue), and other taxa (grey). The middle ring shows PD-vs-control differential abundance (log2 fold change; red = enriched in PD, blue = enriched in controls); the outer ring shows species prevalence across the cohort. The trait the DMDI hinges on (iron (in)dependence) is phylogenetically conserved: the iron-independent carrier and rescuers form a coherent *Bacilli*/*Lactobacillales* clade (green + orange arc), distinct from the iron-dependent *Bacteroides* competitors (blue arc). Tolcapone’s competitive release therefore operates along phylogenetic lines, supporting the guild-based parameterization of iron dependence from established iron biology, rather than measured per strain in this cohort.

### SUPPLEMENTARY TABLES

| GEM (organism / strain) | Reconstruction | Namespace | Role (figure) | Enzyme-guild annotation evidence |
| --- | --- | --- | --- | --- |
| *E. faecalis V583* | gapseq 2.1.0 (doall) | ModelSEED | Figure 4-9 (tyrDC carrier) | TyrDC (EC 4.1.1.25) guild by literature/annotation (Maini Rekdal 2019); modeled in the drug-transform layer |
| *B. thetaiotaomicron VPI-5482* | gapseq 2.1.0 (doall) | ModelSEED | Figure 4-9 (iron-dependent commensal) | – |
| *E. coli K-12 MG1655* | gapseq 2.1.0 (doall) | ModelSEED | Figure 4-9; Type II GUS in Figure 7 | beta-glucuronidase (EC 3.2.1.31) present in GEM (rxn11788_c0, rxn15727_c0) |
| *B. fragilis NCTC 9343* | gapseq 2.1.0 (doall) | ModelSEED | Figure 4 commensal | – |
| *P. distasonis ATCC 8503* | gapseq 2.1.0 (doall) | ModelSEED | Figure 4 commensal | – |
| *B. adolescentis ATCC 15703* | gapseq 2.1.0 (doall) | ModelSEED | Figure 4 commensal | – |
| *Streptococcus salivarius* | gapseq 2.1.0 (doall) | ModelSEED | Figure 6 keystone (iron-independent, tyrDC-negative) | no tyrosine-decarboxylase reaction in GEM; LAB (Mn-using) → iron-independent |
| *Eggerthella lenta (*strain *APC055-529-1D, NZ_CP089331.1)* | gapseq 2.1.0 (doall) | ModelSEED | Figure 7-9 Type I (digoxin/Cgr2) | Cgr2 digoxin inactivation + arginine repression (Haiser 2013); modeled in layer |
| 15 gut commensals | gapseq 2.1.0 (doall) | ModelSEED | Figure 6 iron-dependent screen panel | iron-dependent (non-LAB) → starved by tolcapone |

**Table S1:** Provenance and enzyme-guild annotations for genome-scale metabolic models (GEMs) used in this study. For each bacterial strain or consortium panel, the table reports the organism and strain identifier, reconstruction pipeline and version (gapseq v2.1.0), metabolic database namespace (ModelSEED), simulation role across Figures 5-8, and the literature or genomic annotation evidence used to assign transforming-enzyme guilds (tyrDC, Cgr2, and β-glucuronidase) and iron-dependence status.

https://docs.google.com/spreadsheets/d/1EGANsEuEF6Xq2SDTdbIDHsK5cot4hp6PdcpIX9GvPC8/edit?usp=sharing

**Table S2:** Full per-pair benchmark of predicted versus measured gut-bacterial drug metabolism. All 1,480

drug-strain pairs underlying the direction benchmark (Figure 3, Table 2), spanning the 20 drugs with a characterized transforming enzyme across the gut bacterial strain panel of Zimmermann et al. 2019. For each pair the table reports the drug, the bacterial species/strain, µODE’s prediction score and predicted enzyme-guild carriage, assigned by homology to the characterized transforming enzyme (e-value $<1 \times 10^{-10}$, percent identity ≥30%), the measured outcome (whether the drug was depleted and the measured percent depletion) from Zimmermann et al. 2019, and the mechanism-characterization flag. Aggregate performance over all pairs: direction AUROC=0.72 (permutation null 0.55, 95% CI 0.51-0.61), sensitivity 0.58, specificity 0.82, depletion-magnitude Spearman ρ=-0.04, confirming that µODE’s reliable output is interaction direction, not magnitude.

| Parameter / Quantity | Value | Provenance Status | Source & Notes |
| --- | --- | --- | --- |
| *E. lenta* suppression (entacapone-Hi, Exp. 1 & 2) | 27x down, 29x down | Measured | Pereira et al. 2024 Supplementary Tables (absolute abundance) |
| *E. lenta* response (entacapone-Low, 20 µM) | 1.67x up | Measured | Pereira et al. 2024 Supplementary Tables; no collapse at 20 µM |
| *E. lenta* response (loxapine control) | 0.94x (null) | Measured | Pereira et al. 2024 Supplementary Tables; non-chelator control |
| *E. lenta* iron rescue (+1 mM Fe / Fe-preloaded) | 3.75x / 5.93x | Measured | Pereira et al. 2024 Supplementary Tables; partial rescue (DMSO+Fe control anomalous at 70x down) |
| Shared carrying capacity ($K$) | 0.3 gDW/L | Literature-derived | Luminal biomass bound (~$10^8$-$10^9$ CFU $mL^{-1}$) |
| Iron Monod half-saturation ($K_s$) | 1 µM | Literature-derived | Bacterial iron requirement (~0.3-4 µM Fe) |
| Nitrocatechol-Fe chelation stoichiometry ($c$) | 1:1 (1.0/µM) | Literature-derived | Ferric complexation stoichiometry |
| Entacapone-Low / Entacapone-Hi | 20 µM / 1,965 µM | Measured / Literature-derived | Community low dose / estimated colonic concentration (Pereira et al. 2024) |
| Microbiota-accessible luminal iron ($Fe_{tot}$) | >20 µM | Data-constrained bound | Lower bound forced by absence of *E. lenta* collapse at 20 µM entacapone-Low under 1:1 chelation |
| Enterobactin vs. entacapone affinity | pFe=49 vs. pFe=19.3 | Literature-derived | Raymond et al. 2003; *J Pharm Sci* 1997 (PMID 9232524) |
| Three-guild iron assignment | Guilds (i), (ii), (iii) | Literature-derived | Pereira et al. 2024 (*entB/fepA* genetics) & Koppel et al. 2018; not recoverable from GEMs |
| Digoxin Cgr2 kinetic parameters ($K_m$, $v_{max}$) | Representative ($v_{max}$=3.0) | Representative / flagged | Haiser et al. 2013; Koppel et al. 2018 ([4Fe-4S]+FAD); used for direction only |

| | | | |
|---|---|---|---|
| Colonic transit washout rate ($D$) & time to 27x arrest | 0.0125, 0.025, 0.05 $h^{-1}$ → 11.0, 5.5, 2.7 d | Analytic derivation | Elementary washout $t=\ln(27)/D$ at $\mu=0$ across 80, 40, 20 h turnover (colonic transit ~12-48 h) |

**Table S3:** Parameter provenance for the prospective entacapone-*Eggerthella lenta*-digoxin DMDI analysis. All parameters are evidence-based and classified as measured experimental inputs re-analyzed from Pereira et al. 2024, literature-derived constants, data-constrained bounds, analytic transit derivations, or flagged representative values. Guild membership is literature-derived because automated genome-scale reconstructions fail to resolve taxon-specific iron physiology or Cgr2’s non-canonical [4Fe-4S] cofactor requirement.
